# Optogenetic-level control of single cells: photo-locomotion without genetic modification

**DOI:** 10.64898/2026.12.15.774275

**Authors:** Seyed Masoumi Lari, Chloé Courdurié, Christopher J. Barrett, William J. Pietro, Ozzy Mermut

**Affiliations:** Department of Physics and Astronomy, York University, Toronto, ON, Canada; Department of Biology, York University, Toronto, ON, Canada; Department of Chemistry, McGill University, Montreal, QC, Canada; Department of Chemistry, York University, Toronto, ON, Canada

**Keywords:** Optical cell control, Azobenzene, Molecular photoswitching, Immotile Dinoflagellates, Photoinduced cell motion

## Abstract

Optogenetics has emerged as a transformative approach for optical cellular control, allowing researchers to manipulate biological circuits with high spatiotemporal precision. However, it primarily relies on introducing light-sensitive proteins via the genetic modification of target cells. Alternatively, photoswitchable molecules enable reversible, light-driven control of biological activity without requiring genetic manipulation. In particular, amphiphilic azobenzene derivatives can intercalate into cell membranes, where light-induced E-Z isomerization alters membrane properties. Here, we employ the marine dinoflagellate *Pyrocystis fusiformis* as a model system and demonstrate that incorporating an amphiphilic azobenzene induces motility upon illumination in this naturally immotile organism. The traveled distances (over hundreds of micrometers) depend on the azobenzene concentration, molecular structure, and irradiation power, with motility occurring only in the presence of a lipid membrane and exclusively upon E-to-Z photoisomerization. Furthermore, mean squared displacement analysis reveals directional movement away from the light source, consistent with ballistic motion rather than diffusive behavior. Overall, these findings establish membrane-targeting photoswitches as a simple, non-genetic tool to program directional motion in living cells.

---

Bilayer membranes play a key role in the fundamental biological processes of cells in living systems.^1–3^ However, tools to manipulate membranes are still lacking, particularly methods that do not rely on external mechanical forces or direct intervention.^4^ Previous approaches to optical cellular control have primarily relied on endogenous photoreceptors or optogenetic techniques that require genetic modification to introduce or alter light-responsive proteins.^5–7^ To overcome this limitation, reversible strategies based on synthetic photoswitchable compounds offer an attractive alternative, using light as a non-invasive stimulus with high spatiotemporal resolution. Among photoswitches, azobenzenes have been widely used as powerful molecular tools to control biomolecules due to their ability to undergo reversible wavelength-specific photoinduced E(*trans*)-Z(*cis*) isomerization.^8,9^ Azobenzenes have broad applications in biology and photo-pharmacology^10,11^ as molecules used for selective control of ion channels,^12,13^ G protein-coupled receptors,^14,15^ and enzymatic receptors.^16^ In addition, they can incorporate into the membranes of living systems,^17^ presenting a unique, biocompatible, and non-invasive opportunity to manipulate cells with light, without the need for genetic modification.^11,18^

The main challenge of this approach lies in the complexity of biological cell membranes. Model systems such as lipid layers or vesicles have been studied both experimentally and by molecular dynamics (MD) simulations.^19–23^ To date, there have been some examples of manipulating living systems with azobenzenes. Recently, de Souza-Guerreiro *et al.* demonstrated optical modulation of bacterial membrane potential in cells of the Gram-positive bacterium *Bacillus subtilis* incorporated with a membrane-targeted azobenzene (Ziapin2).^24^ In addition, Shioji *et al.* developed an azobenzene containing a fluorophore that can cause cell lysis in live cells under irradiation in its absorption band.^25^ Höglsperger *et al.* evidenced a photoresponsive shape transformation of red blood cells in presence of a sulfated tetraethylene glycol azobenzene amphiphile (PDPES).^17^ Through experiments and MD simulations, change in cell surface area was found to be most likely due to the degree of incorporation of each isomer in the plasma membrane directly linked to the hydrophilicity/hydrophobicity of both isomers.

To extend this membrane-targeting strategy from passive morphological perturbations to active behavioral control, dinoflagellates represent an ideal model system due to their complex environmental responsiveness and ecological relevance.^26–28^ Dinoflagellate organisms have also been proposed for promising new biotech and medical uses such as for rapid screening of biotoxins and antifungal therapeutic drugs,^29^ anticancer agents,^30^ and pain management.^31^ Dinoflagellates are single-celled photosynthetic eukaryotes, typically on the order of 100-1000 µm in size (considerably larger than many commonly studied eukaryotic cells), that are present in marine ecosystems, particularly within the photic zone of oceanic environments.^32^ In particular, *Pyrocystis fusiformis* has been a popular choice as a model organism of study in bioluminescence research and biosensing applications.^33–36^

Here, we report the light-induced displacement of naturally immotile *P. fusiformis* cells mediated by the amphiphilic photoswitch PDPES. UV-Vis spectroscopy first confirmed the cellular uptake and reversible E–Z photoisomerization of PDPES within *P. fusiformis*. Subsequent trajectory analysis quantified the distance and directionality of this light-driven motion by systematically varying azobenzene concentration, irradiation wavelength and power, photoswitch structure, and control substrates using non-living or membraneless systems. Overall, this strategy opens new avenues for the non-genetic, reversible optical control of cellular motility.

## Results and Discussion

### Cellular Association and Photoswitching of PDPES in *P. fusiformis*

UV-Vis absorption spectra of PDPES in f/2 media is shown in Figure 1A and is identical to previously reported spectra of PDPES in basal medium.^17^ For E isomer, PDPES exhibits a characteristic absorption band centered at 347 nm from the π-π* transition as well as at the lowest energy band in the visible range around 430 nm corresponding to the n-π* transition. Non-coherent UV light (λ_E-Z_ = 365 nm) irradiation for 30 s allowed photosiomerization PDPES in solution to a Z-enriched photostationary state (PSS) as demonstrated by the decrease in intensity of the π-π* band and the increase of the n-π* band. The irradiation of λ_Z-E_ = 475 nm for 1 min induced the back photoisomerization of PDPES in solution to the initial E-enriched photostationary state. The thermal Z to E half-life of PDPES is very slow and has been measured at 25°C in water by Höglsperger *et al.* to be 63.8 h.^17^ *P. fusiformis* cell suspensions were incubated with PDPES (E, 500 µM), subsequently washed and resuspended in f/2 medium. The resulting absorption spectrum displayed a profile comparable to that of PDPES in f/2 solution (dashed blue line in Figure 1A). Upon λ_E-Z_ = 365 nm irradiation, the spectral changes observed in the cell suspension were consistent with the E-to-Z photoisomerization of PDPES in solution, demonstrating that the compound retains its photoswitching ability when associated with cells.

**Figure 1:**
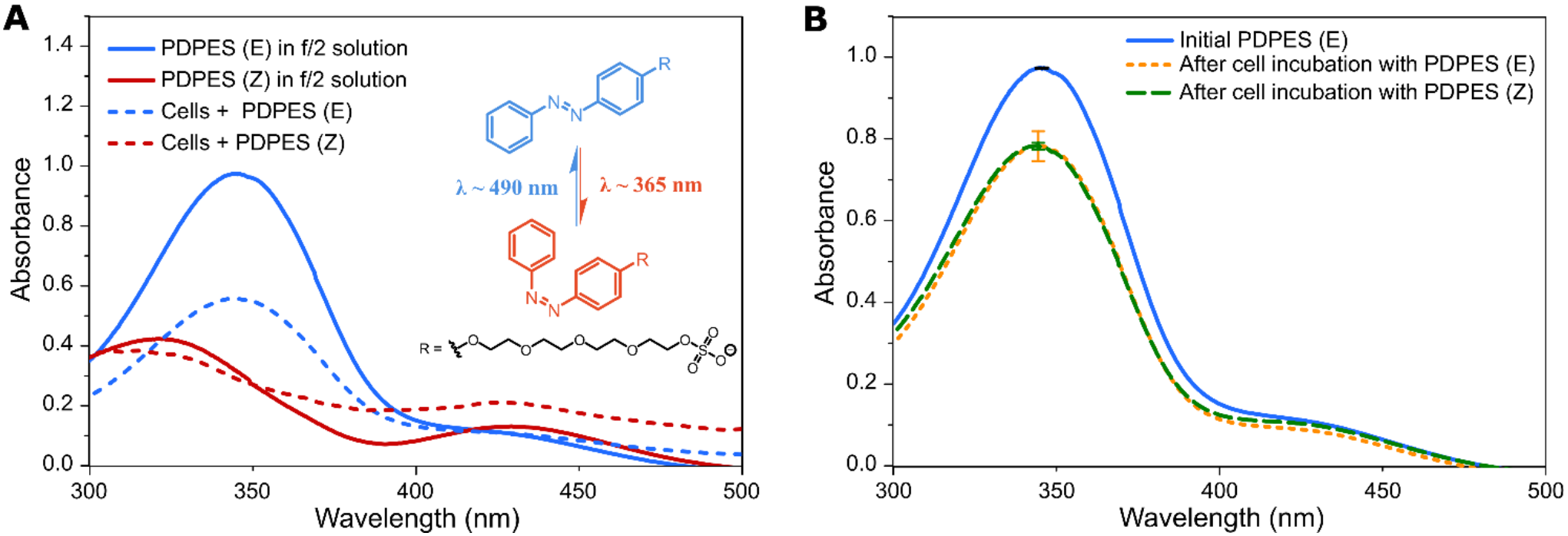
Cellular uptake of PDPES and its photoswitching properties in the presence of cells. (A) UV-Vis absorption spectra of PDPES (50 µM) in its E and Z forms in f/2 medium, compared with washed *P. fusiformis* cells incubated with PDPES (E, 500 µM) before and after E-to-Z photoisomerization via UV irradiation (365 nm, 30 s). (B) UV-Vis absorption spectra of a 50 µM PDPES (E) reference solution in f/2 medium (solid blue curve) compared to supernatants collected after incubating *P. fusiformis* with either 50 µM PDPES (E) (dotted orange curve) or 50 µM PDPES (Z) followed by back-isomerization to the E form (475 nm, 1 min; dashed green curve). Spectra represent the mean of three independent replicates (*n* = 3).

To investigate whether the initial photoisomeric state of PDPES influences its cellular uptake, *P. fusiformis* cell suspensions were incubated with either PDPES (E) or PDPES (Z) (50 µM). UV-Vis absorption spectra of the collected supernatants revealed a comparable decrease in PDPES absorbance for both initial photoisomeric states (Figure 1B), suggesting similar cellular uptake regardless of the initial E/Z configuration.

### Light-induced motility of *P. fusiformis* in the presence of PDPES

To examine effects of PDPES photoswitching on the behaviour of *P. fusiformis*, cells were mixed with PDPES and observed by microscopy while irradiating the sample with directional 365 nm irradiation. An unusual light-induced displacement of a PDPES-containing *P. fusiformis* cell in suspension was observed, with the cell moving away from the direction of light propagation. We refer to this newly observed phenomenon as PDPES-induced “photo-locomotion”. Specifically, cells incubated with 500 µM PDPES and irradiated for 5 s traveled an average distance of 291 ± 14 μm which is more than one body length (Figure 2, blue bar). Across *n* = 15 independent replicates, this corresponds to an average velocity of 58.2 µm·s⁻¹, acceleration of 50 µm·s⁻², and propulsive force per unit cell surface area of 1.04 mN·m⁻² (see Supplementary Information for calculations). Notably, this light-induced velocity exceeds the passive gravitational sinking speeds reported for marine dinoflagellates (∼3-45 µm·s⁻¹) and approaches the active flagellar swimming regime of motile dinoflagellate species (∼135-330 µm·s⁻¹).^37^ Control experiments reported in Figure 2A demonstrate that there is no significant locomotion on cells alone or incubated with PDPES (E) (in absence of light) as well as no photo-locomotion of cells alone upon 365 nm irradiation.

**Figure 2:**
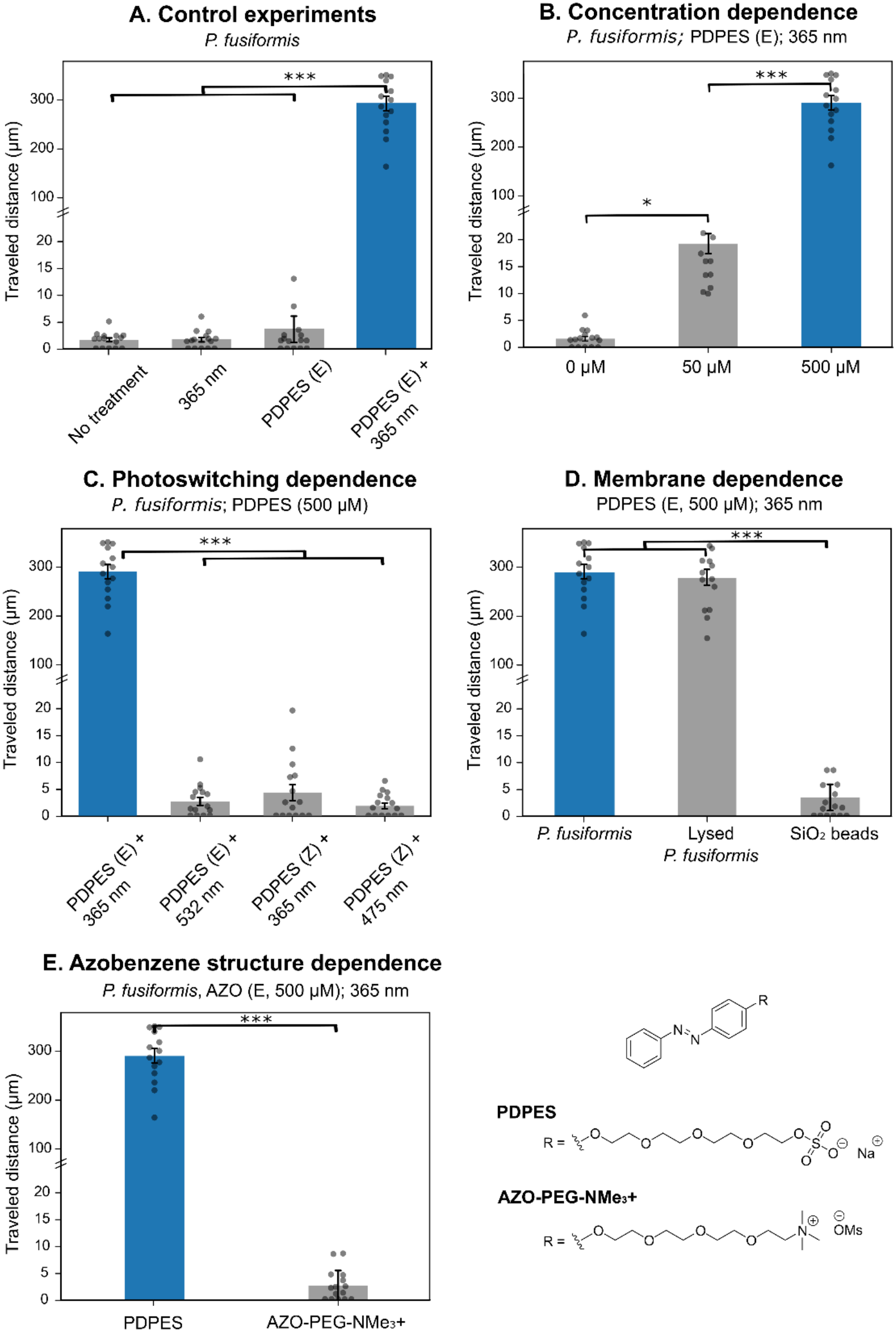
Traveled distance after 5s under 365 nm irradiation. (A) Control experiments on *P. fusiformis*; (B) influence of PDPES (E) concentration on *P. fusiformis* displacement under 365 nm irradiation; (C) control experiments on the photoswitching dependence; (D) comparison of *P. fusiformis* cells displacement with lysed *P. fusiformis* cells and inorganic SiO_2_ beads displacement; and (E) control experiments on a positively charged azobenzene evidencing azobenzene structure dependence. Individual values are reported for standard deviation evaluation, and error bars represent ±S.E.M on fifteen independent replicates (n = 15, N = 1). Blue bar is reproduced in every graph as the reference.

Moreover, concentration dependence of the phenomenon was probed using *P. fusiformis* cells incubated with 0, 50 and, 500 µM of PDPES (E) (Figure 2B). After 5 s irradiation at 365 nm, cells experienced an average traveled distance of 2 ± 1 μm, 19 ± 2 μm and 291 ± 15 μm respectively, evidencing a clear concentration dependence of the photo-locomotion mechanism. Given that a high traveled distance was obtained with 500 µM PDPES (E) treatment of samples, this concentration was used for all subsequent experiments.

To further confirm that the effect is specifically associated with PDPES photoisomerization, the influence of the irradiation wavelength as well as the isomer form used have been investigated with 500 µM PDPES (E) (Figure 2C). The non-displacement of the cell under non-absorbative irradiation at 532 nm strengthen the hypothesis of a photoswitching related phenomenon and suggest that the process is not only thermic. Moreover, previous theoretical studies on materials demonstrate that thermal effects of the irradiation beam play a negligeable role in azobenzene switching.^38^ When PDPES is pre-converted to its Z isomer prior to incubation with cells, irradiation at 365 nm does not induce any displacement, consistent with the absence of further photoisomerization. Similarly, although reverse photoisomerization (Z to E) of PDPES was shown to be possible at λ_Z-E_ in f/2 solution, irradiation of *P. fusiformis* cells combined with PDPES (Z) at 475 nm did not result in significant linear traveled distance compared to relevant controls, likely due to the weak absorption of the Z isomer at this wavelength.

To probe the membrane-dependence of this phenomenon, similar experiments have been conducted on lysed *P. fusiformis* cells (dead cells), as well as inorganic silica beads (Figure 2D). Results further show that the nearly same linear traveled distance phenomenon exists in lysed *P. fusiformis* cells incubated with PDPES (E) under 365 nm irradiation with 279 ± 16 μm traveled in 5s whereas no displacement was observed in identical experiments on inorganic SiO_2_ beads (relatively similar in size and radius to that of *P. fusiformis*). Consequently, this locomotion effect is not limited to intact living cells.

The effect of the azobenzene structure was then investigated by reproducing the experiment with a positively charged azobenzene (AZO-PEG-NMe_3_+) bearing an ammonium end instead of a sulfonic acid end (Figure 2E). Interestingly, 365 nm irradiation induced no significant cell movement, consistent with cellular uptake measurements showing no association between AZO-PEG-NMe₃⁺ and *P. fusiformis* cells (Supplementary Fig. 1). This finding highlights the critical role of the side chain, and particularly its headgroup charge, in governing azobenzene-cell association.

Finally, the displacement of *P. fusiformis* cells follows an exponential increase as a function of light illumination intensity (Figure 3). This trend is consistent with first-order photoisomerization kinetics, whereby the Z-isomer fraction increases exponentially with irradiation dose before reaching a photostationary plateau.^17^ This further supports that light-induced motion is a result of the photoisomerization of PDPES from the E to Z state. Together, these findings indicate that the observed displacement is not simply a physical effect of irradiation but instead relies on a membrane-associated localization of PDPES.

**Figure 3:**
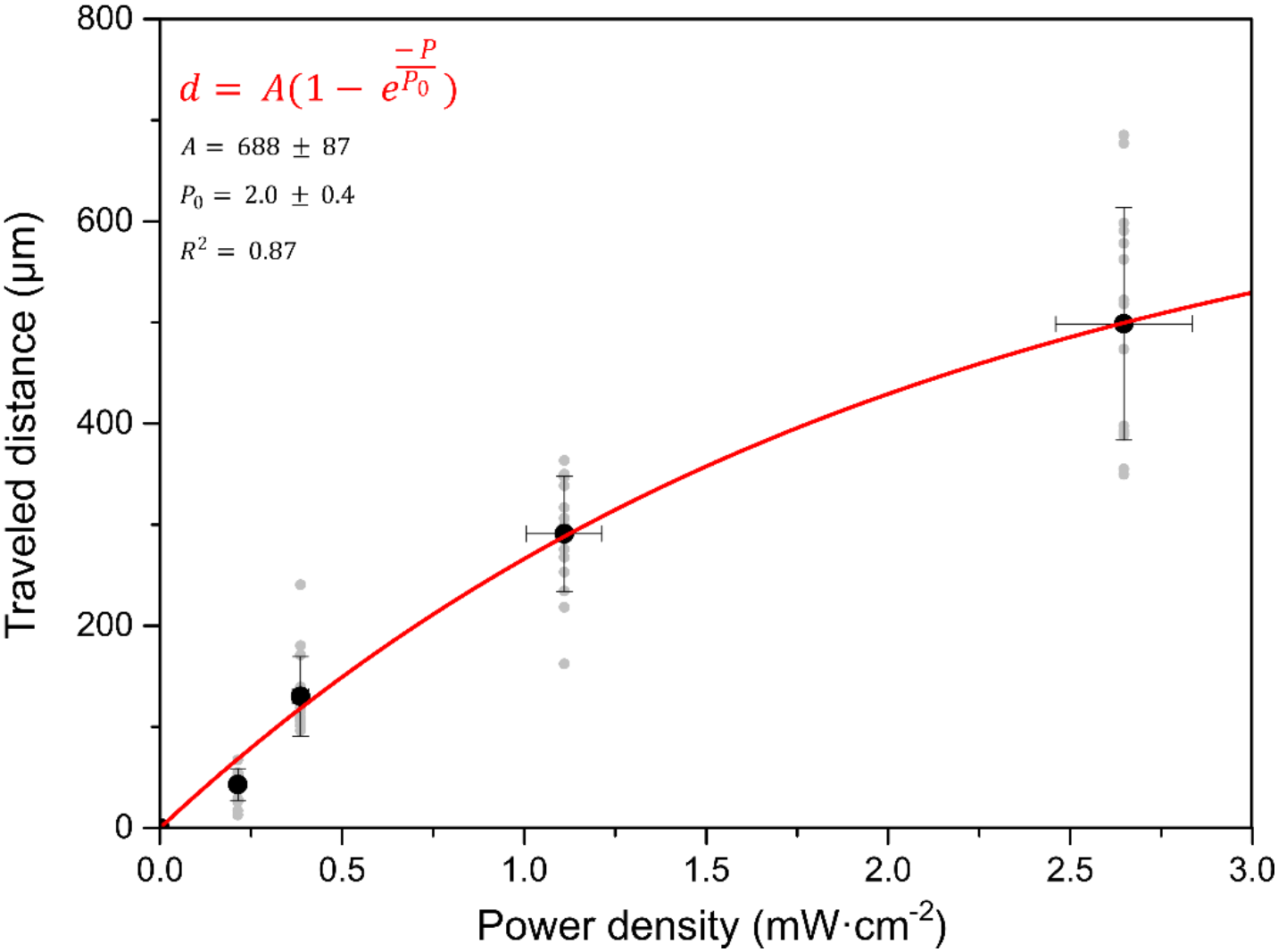
Effect of the power density of the light source on traveled distance. Traveled distance of cells upon 365 nm irradiation during 5 s while varying the power density of the UV-light source at 365 nm. Individual values are reported for standard deviation evaluation, and error bars represent ±S.E.M on fifteen independent replicates of the same population (n = 15, N = 1).

### Directionality of *P. fusiformis* Cells movement

Directionality of the displacement of *P. fusiformis* cells have been further investigated as cells are moving away from the direction of light propagation in these experimental conditions. Typical cell displacement is presented in Figure 4 (Supplementary Video 1) as a single *P. fusiformis* cell.

**Figure 4:**
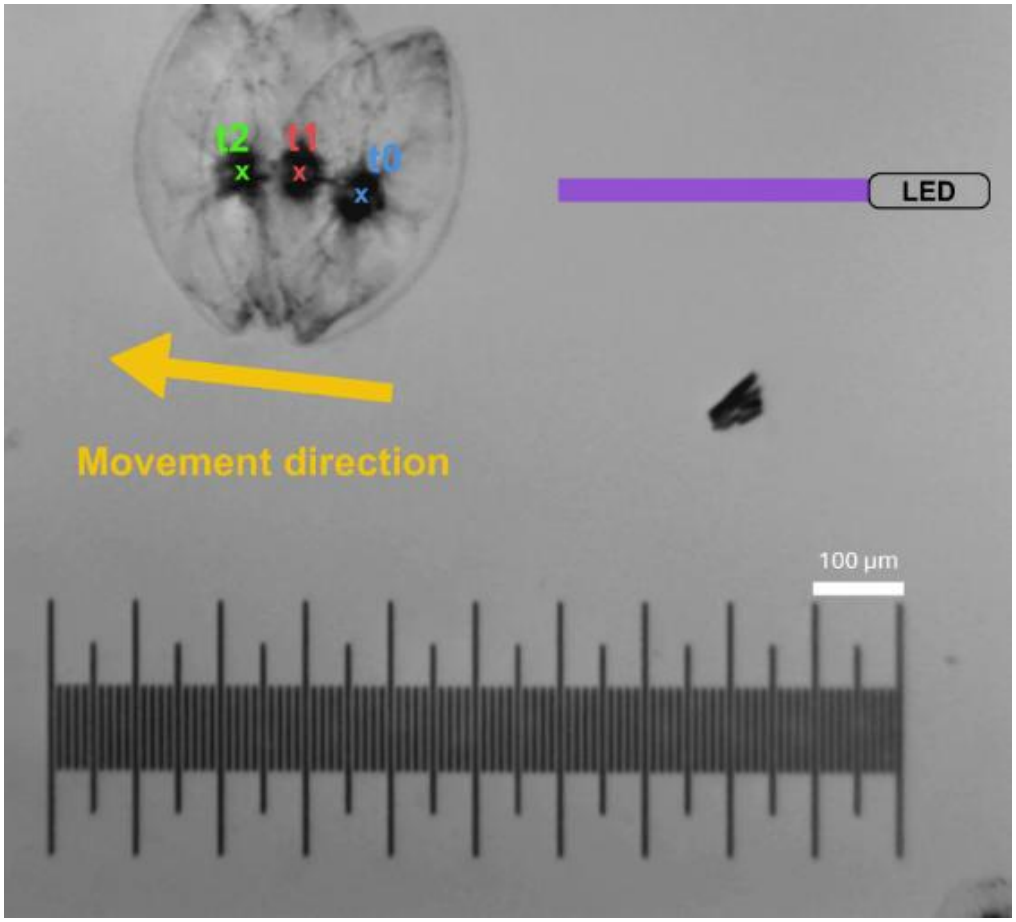
Sequential displacement of *P. fusiformis* cell after treatment with 500 µM PDPES under 365 nm irradiation. Stacked microscope images at t0 = 0 s, t1 = 2.5 s and t3 = 5 s.

*P. fusiformis* cells incubated with 500 µM of PDPES (E) were irradiated for 10 s with 365 nm LED and for each 1s interval (Exact traveled distance and angle are reported in Supporting Information). Figure 5A demonstrates that during each 1s interval, cells are moving at maximum ± 45° (blue cone) with respect to irradiation direction (purple cone). The Rayleigh test for circular uniformity in the directionality analysis provides evidence of a uniform direction of motion, indicating that the average angle of travel (path angle) of the cells (*θ̄* = 1.4^∘^ ± 12.1^∘^) relative to the direction of the LED irradiation (365 nm) is significantly different from the circular uniformity criterion (R= 0.987, p < 0.0001, n = 9, N = 3) (Figure 5A). This result supports that cellular displacement occurs in one direction, opposite to the source of irradiance.

**Figure 5:**
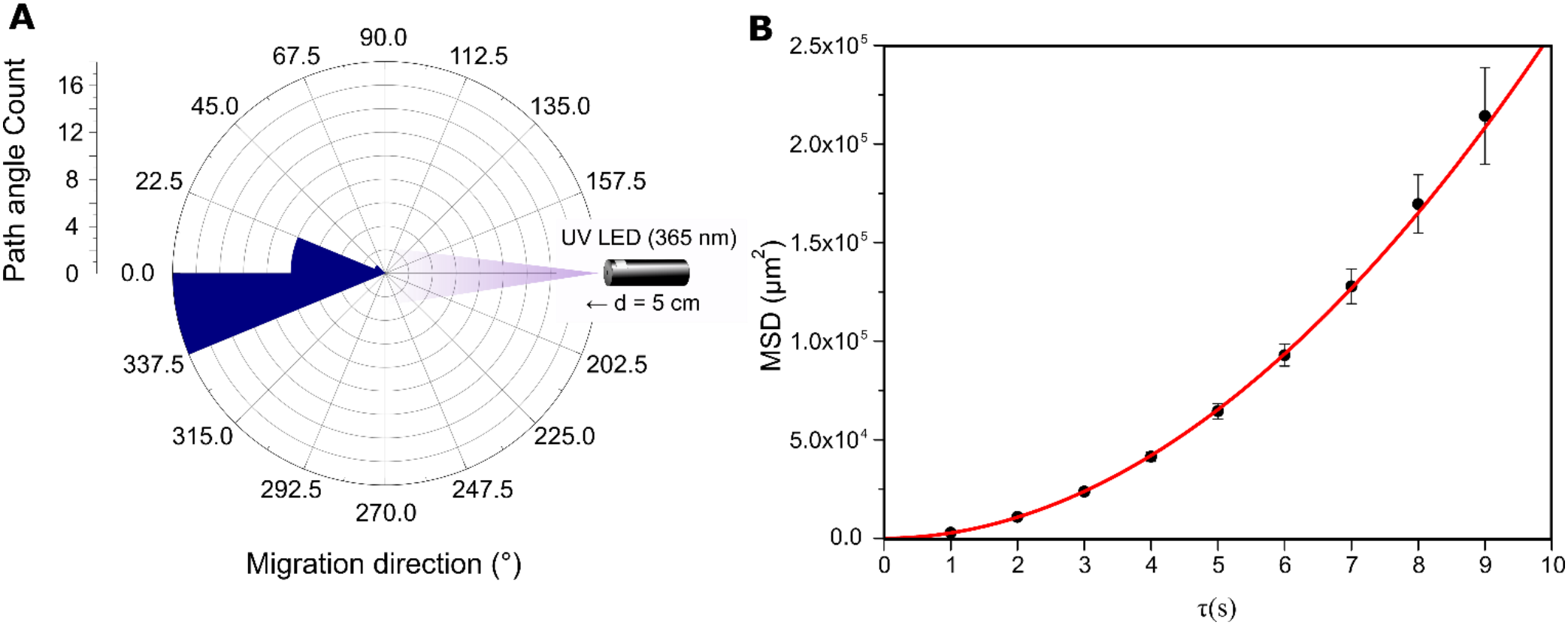
Directionality study of the photoinduced motion in *P. fusiformis* cells incubated with 500 µM of PDPES (E) irradiated for 10s with 365 nm LED. (A) Rose plot of displacement direction of *P. fusiformis* cells. Purple cone represents direction of LED UV light relative to analyzed cells (parallel and ∼ 180° relative to average path angle). Path angle counts (blue cones) represent the number of 1 second cell trajectories that followed that specific directional angle during UV illumination. (B) Linear mean square displacement (MSD) of *P. fusiformis* cells. MSD as a function of time lag (τ) was calculated from three independent cell trajectories in two dimensions. Points represent the averaged MSD at each τ, with error bars indicating the standard deviation from the mean (±SD) at each point. The cyan line shows a power-law fit of the form **MSD(*τ*) = *Aτ^α^*, MSD(*τ*) = 2740 × *τ*^1.974^ (R² = 0. 992).**

Moreover, mean-squared displacement (MSD) analysis of the cell trajectories confirmed persistent, directional motion (Figure 5B). Fitting the MSD curves to a power-law model (MSD(*τ*) = *Aτ^α^*) yielded MSD(*τ*) = 2740 × *τ*^1.974^ with R² = 0.992, with an anomalous diffusion exponent α = 1.97 (95% bootstrap confidence interval: 1.96–2.02). A one-sample *t*-test across three independent cell trajectories confirmed that α did not significantly differ from 2 (t = 2.556, P > 0.125), indicating a ballistic regime (*α* ∼ 2) rather than Brownian diffusion (*α* = 1). Collectively, these results demonstrate that localized PDPES photoisomerization drives active, directed propulsion rather than random drift.

### Potential Theoretical Mechanism of PDPES Induced Photo-locomotion

Given the directional nature of the UV irradiation and the large size and optical density of *P. fusiformis* cells (∼200–300 µm), light attenuation across the cell body likely results in greater E-to-Z photoisomerization on the side proximal to the light source than on the distal side (Figure 6). This asymmetric distribution of E and Z conformations around the cell periphery is expected to generate an interfacial tension gradient across the membrane, thereby inducing a Marangoni effect.^39^ In fluid mechanics, a surface tension gradient drives fluid flow along the interface from regions of lower surface tension toward regions of higher surface tension;^40^ by conservation of momentum, a suspended body is propelled in the opposite direction, toward the region of lower surface tension. Because PDPES (Z) exhibits a higher interfacial tension than the E isomer,^17^ the UV-illuminated proximal side (Z-enriched) corresponds to a region of higher surface tension, whereas the shaded distal side (E-enriched) maintains a lower surface tension (Figure 6). Consequently, interfacial fluid flow from the distal to the proximal pole propels the cell away from the light source, in direct agreement with our experimental trajectories and ballistic MSD scaling.

**Figure 6:**
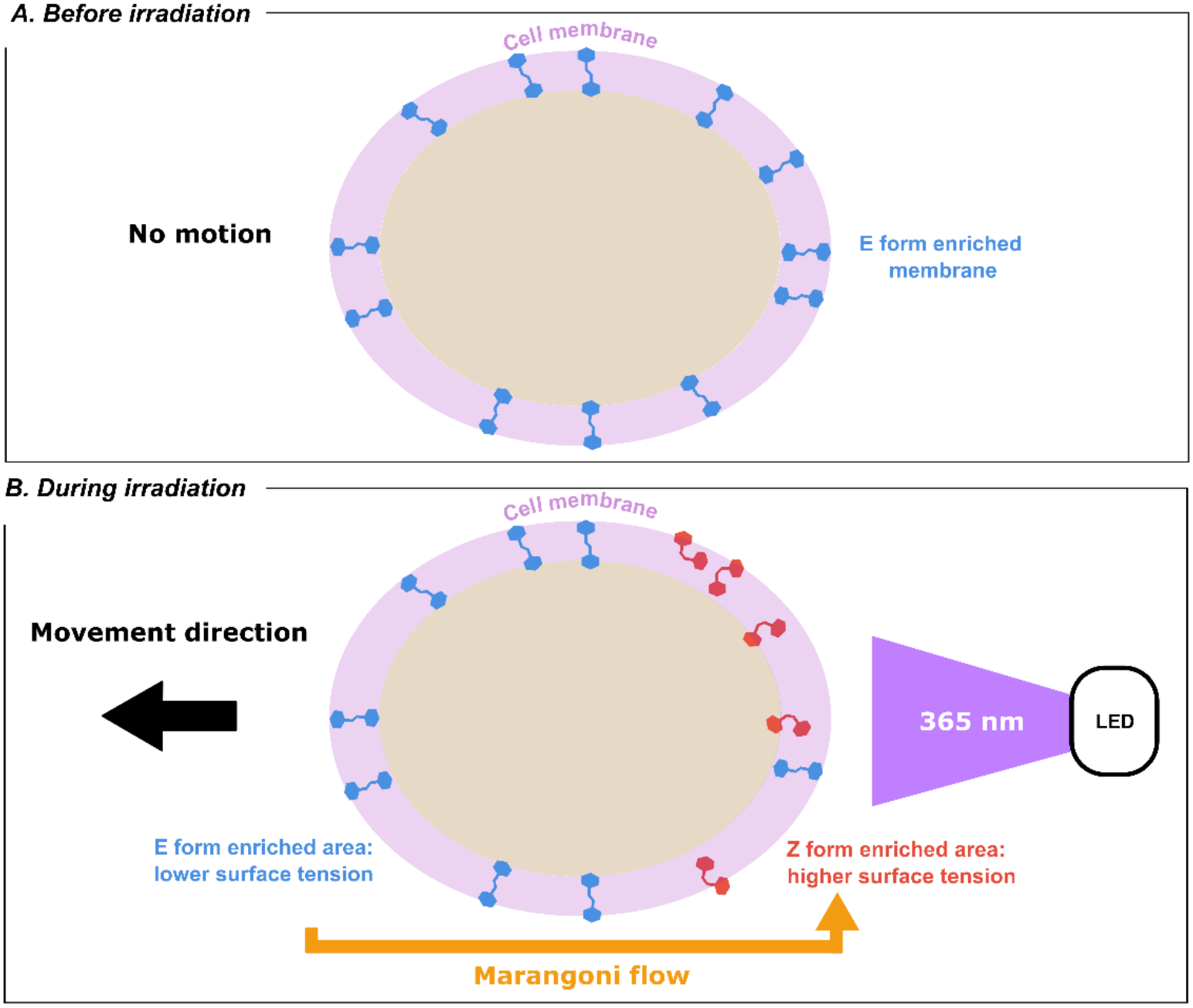
Schematic representation of the proposed theoretical mechanism based on Marangoni flow. (A) PDPES (E) is incorporated in cell membrane and no motion occurs before irradiation. (B) 365 nm irradiation leads to a Z-enriched area proximal to the light source which induced a surface tension differential with the E-enriched area far from the light source, leading possibly to a Marangoni flow and the cell motion.

The concentration and power density dependences of the photo-locomotion further support this mechanism, as higher PDPES concentrations increase the density of membrane-associated photoswitches, amplifying the surface tension gradient and the resulting Marangoni flow. A similar light-driven Marangoni propulsion has also been reported for synthetic azobenzene systems on hydrophobic polymer films, arising from differences in polarity and interfacial tension between the E and Z isomers.^41^ Nevertheless, further molecular dynamics simulations and direct structural characterization of PDPES insertion into the *P. fusiformis* cell envelope will be required to fully resolve the microscopic mechanism underlying this PDPES-induced photo-locomotion.

## Conclusion

Here, we report the light-induced locomotion of naturally immotile *P. fusiformis* cells mediated by a membrane-localized photoswitch (PDPES). This phenomenon presents a unique opportunity to alter behavior at the single cell level with light. We propose a possible mechanism for the non-random two-dimensional directed movement using the photoswitching property of PDPES rationalized by the Marangoni effect via the creation of a surface tension differential. The discovery of this phenomenon provides a new framework for the manipulation of individual cells – optogenetics without genetic modification – a transformative approach with far-reaching applications in the fields of medicine, medical research, microfluidics, and cell biology.

## Methods

### Synthesis of azobenzene compounds

PDPES and AZO-PEG-NMe_3_+ were synthesized according procedures already published in the literature^17,42^ and details are reported in Supporting Information.

### Cell culture

To prepare parent cell cultures for all experiments, cell populations of *P. fusiformis* were purchased from PyroFarms. 20 mL of PyroFarm cell populations were combined with 100 mL of prepared f/2 solution (see SI for details) in 250 mL Erlenmeyer flasks. Flasks were placed in a light-tight box with a LED grow light designed to mimic natural sunlight (Briignite A19 11W full spectrum (380-800nm) 1000 lm LED grow light). The LED grow light was set a 12-hour light on / light off cycle to mimic the natural circadian cycle of *P. fusiformis* cells.

### Cell counts

For each sample, 1 mL of culture was transferred onto a manual Sedgewick Rafter counting chamber and observed under 25× total magnification. Cells were manually counted across 10 defined grid boxes, each corresponding to a volume of 50 µL. To avoid double counting, only cells fully contained within a grid box or intersecting the top and left boundaries were included. Counts obtained from the 10 boxes were averaged and extrapolated to determine total cell concentration per mL for each sample.

### Photoswitching of PDPES in *P. fusiformis* Cells

A 3 mL suspension of *P. fusiformis* in f/2 medium (438 ± 80 cells mL⁻¹) was mixed with 3 mL of an aqueous PDPES (E) stock solution (1 mM) to yield a final concentration of 500 µM. After a 10 min incubation to allow membrane association, the suspension was transferred to a short glass column fitted with a 5 µm filter paper to remove unbound PDPES by filtration. The retained cells were washed continuously with 20 mL of fresh f/2 medium and subsequently resuspended in 3 mL of f/2 medium.

Extracted cells were first allowed to settle for 3 min so that the optical beam passed exclusively through the supernatant, confirming the absence of residual free PDPES (Supplementary Fig. 2). The cuvette was then gently shaken to resuspend the cells into the optical path, and the spectrum of cell-associated PDPES was acquired after a 5 s delay to allow mechanical bioluminescence to subside. To assess photoswitching in cell-bound PDPES, the cuvette was irradiated externally with the 365 nm UV LED for 30 s, shaken, and re-measured after the same 5 s delay. Untreated *P. fusiformis* cells (both settled and suspended) served as baseline controls (Supplementary Fig. 2).

### Relative uptake of PDPES (E) and PDPES (Z) by *P. fusiformis*

All uptake experiments were performed in a dark room illuminated only by red ambient light to prevent unintended photoisomerization of PDPES. For both E- and Z-isomer assays, P. fusiformis suspensions in f/2 medium were adjusted to a density of 1,578 ± 313 cells·mL⁻¹ (mean ± s.d.). For each replicate, 2.85 mL of cell suspension was mixed with 150 μL of a 1 mM PDPES stock solution in f/2 medium, used either directly in its E form or after pre-irradiation with UV light (λ_E-Z_ = 365 nm, 30 s) to generate the Z isomer, yielding a final volume of 3.0 mL and a final PDPES concentration of 50 μM. After a 5 min incubation, the suspension was passed through a column fitted with qualitative filter paper (11 μm particle retention; Whatman, WHA1001090) to remove the cells, and the UV-Vis absorption spectrum of the cell-free filtrate was recorded. For the PDPES (Z) uptake assay, the collected filtrate was subsequently irradiated with blue light (λ_Z-E_ = 475 nm, 1 min) to convert the Z isomer back into the E form prior to UV-Vis measurement. Cell-free solutions of 50 μM PDPES (E) and 50 μM PDPES (Z) in f/2 medium, subjected to the identical filtration and irradiation steps, served as baseline controls. Each condition was performed in triplicate (n=3) using the same parent cell population.

### Light-induced motility of PDPES-treated *P. fusiformis*

#### Sample preparation

A 200 μl sample of a population of *P. fusiformis* cells was combined with 200 μL of 1 mM PDPES (E) to make a final solution of *P. fusiformis* cells suspended in 500 µM of PDPES (E). The solution with the cells was transferred to a microscope glass slide without a coverslip to allow suspension of *P. fusiformis* cells in the f/2 + PDPES medium. Only cells that ranged from 200 – 300 µm in length and 100 – 200 µm in width were used (Supplementary Fig. 3), which correspond to a calculated average cell mass of ∼2−3 µg (assuming a cell density (ρ_cell_) approximately to the density of water (ρ_H_2_O_), ρ_cell_ = 1.0 g.mL^-1^), in order to maintain consistent approximate size and mass for observed cells. Only cells that were capable of bioluminescence during their night time circadian clock were selected to ensure live cells were utilized for the study.^43^

#### Traveled distance characterization

After the cells were visually confirmed to cease movement resulting from their transfer onto the slide, the suspended sample was irradiated with λ_E-Z_ = 365 nm LED for 5 seconds from the right in a direction parallel relative to the microscope slide 5 cm away (Supplementary Fig. 4). Linear traversed distance of an individual cell was defined as the linear distance between the position of the cell at the start of illumination and the position of the cell at the end of the illumination. This procedure was replicated fifteen times for one population of *P. fusiformis* cells (n = 15 at N = 1).

Control experiments were performed by systematically varying PDPES concentration, irradiation wavelength in/outside the absorption band of PDPES, and isomeric state. As well, other controls were run by testing conditions without PDPES or with a positively charge azobenzene. A summary of control experiments is shown in Supplementary Table 1. For all experiments with PDPES (Z), a sample of PDPES (E) was irradiated with a λ_E-Z_ for 10 min prior to use for experiments to ensure full E to Z conversion.

To examine effects of PDPES photoswitching on non-living *P. fusiformis* cells, the same procedure was repeated on lysed *P. fusiformis* cells. To select lysed cells, 400 µl *P. fusiformis* cells were combined with 10 µl of trypan blue (0.5% w/v in distilled water) and aspirated five times in a 500 µl Eppendorf tube to lyse cells and allowed to rest for 5 min to allow for integration of the trypan blue dye. Next, 200 µl of this solution was combined with 200 µl of PDPES (E) on a glass slide to make a final solution of *P. fusiformis* cells suspended in 500 µM of PDPES (E). Only cells that were dyed blue (indicating lysis) and selected under identical conditions stated for living cells were utilized for analysis. Control experiments were performed similarly for lysed *P. fusiformis* cell samples as per live cells (Supplementary Fig. 5).

The effects of PDPES photoswitching on similarly sized bare inorganic bead (SiO_2_), mimicking a *P. fusiformis* cell without a membrane were examined. For comparable measurements to *P. fusiformis* cells, only SiO_2_ beads (obtained from MilliporeSigma) with a similar diameter to the width dimension of *P. fusiformis*, 100 – 200 µm and emulating the mass of the cell, were utilized for measurement (corresponding to a calculated average bead mass of ∼ 2−4 µg, assuming ρ_SiO2_ = 2.2 g.mL^-1^). To prepare SiO_2_ samples, 1.0 g of SiO_2_ was combined with 9.0 g of dH_2_O and 200 µl of this solution was used in place of 200 µl of *P. fusiformis* cells. To suspend the SiO_2_ beads in solution, plastic slides were utilized instead of glass slides to prevent the adhesion of SiO_2_ beads to the surface. Negatives control experiments were performed using the same procedure as previously described for *P. fusiformis* cells (Supplementary Fig. 5).

#### Light intensity vs cell displacement

To evaluate the dependence of motility on light intensity, *P. fusiformis* suspensions (982 ± 219 cells ·mL⁻¹, mean ± s.d.) were prepared and incubated with 500 µM PDPES (E) for 5 min following the standard procedure described above. Samples were then irradiated at 365 nm for 5 s at four different irradiances (2.65, 1.11, 0.39, or 0.21 mW·cm⁻²), adjusted by varying the distance between the LED source and the microscope slide (Supplementary Fig. 6). For these measurements, image sequences were acquired on the same Nikon Optiphot-2 microscope equipped with a 5 MP SWIFT camera and analyzed using calibrated SWIFT imaging software. Linear displacements (n = 15 cells per irradiance from a single population, N = 1) were plotted as a function of irradiance and fitted to an exponential function.

#### Traveled distance statistics

The statistical significance of traveled distance was determined using the non-parametric Kruskal-Wallis ANOVA test followed by post-hoc Dunn’s comparisons test. A non-parametric test was utilized due to the nullification of the assumption of equal variances. Statistical significance was evaluated at a significance threshold α = 0.05.

### Directional characterization of cell movement under irradiation

A 400 μl solution of *P. fusiformis* cells and 500 µM of PDPES were prepared using the same procedure for the cell locomotion study. The solution was transferred to a microscope glass slide and after any mechanical agitation has ceased, the sample was irradiated with λ_E-Z_ for 10 seconds parallel to the microscope slide (5 cm away), and individual cells suspended in the media were analyzed every second for changes in spatial location and angle relative to the direction of light propagation. Instead of the previously used 5 seconds of λ_E-Z_ irradiation, 10 seconds were utilized to provide a larger dynamic range for the study of traveled distance of *P. fusiformis* cells. This procedure was replicated for three independent cells from separate populations with each cell being analyzed for changes in position on the slide and angle relative to the irradiation light (n = 9, N = 3). Directional motion was quantified using the Rayleigh test for circular uniformity, which assesses whether a set of movement directions is non-randomly distributed around the unit circle (see details in SI).^44^ To determine if the observed displacement was non-random, translational dynamics were quantified using mean squared displacement (MSD) analysis wherefor each trajectory, it was calculated as a function of time lag (*τ*) using two-dimensional positional coordinates (*x*(*t*), *y*(*t*)) and *τ* is defined as a temporal separation between two points along a particle’s trajectory.^45^

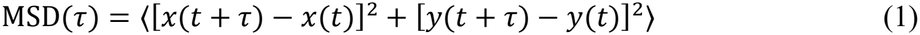

To characterize the mode of motion, the MSD data was fitted to a power-law model:

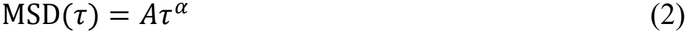

where A is a constant related to motility and *α* is the scaling exponent. Fits were performed using equation 2 for average MSD of three separate *P. fusiformis* cells from three different populations. The fitted MSD scaling exponent *α* for each cell was statistically compared to the theoretical ballistic value of *α* = 2 where *α* of 2 is characteristic of ballistic or strongly directed motion (see SI for details).^45^

