## Supplementary Information for "Optogenetic-level control of single cells: photo-locomotion without genetic modification"

### Table of Contents



1. Instrumentations ... 3
   1.1. Light sources for photoisomerization ... 3
   1.2. Microscopy ... 3
   1.3. UV-vis spectroscopy ... 3
   1.4. NMR spectroscopy ... 3
   1.5. High resolution mass spectrometry (HRMS) ... 4
2. Supplementary methods ... 4
   2.1. f/2 media preparation ... 4
   2.2. Directionality study ... 5
3. Calculations and raw data ... 7
   3.1. Force exerted on P. fusiformis membranes with 500 µM PDPES E under 365 nm irradiation ... 7
   3.2. Rayleigh test of directionality ... 8
   3.3. MSD calculations ... 10
4. Azobenzene synthesis ... 12
5. NMR spectra ... 14
6. Supplementary data ... 18
   6.1. Absorption spectra and cellular uptake of AZO-PEG-$NMe_3^+$ ... 18
   6.2. Movie of P. fusiformis movement upon PDPES E (500 µM) incorporation and 365 nm directional irradiation ... 18
   6.3. Absorption control experiments ... 19
   6.4. Microscopic image of a P. fusiformis cell ... 19
   6.5. Microscopy setup for cell motion studies ... 20
   6.6. Control experiments overview ... 20
   6.7. Displacement control experiments on lysed P. fusiformis and inorganic silica beads 21
   6.8. Power density measurements as a function of distance from the light source ... 21
7. References for Supporting Information ... 22

### 1. Instrumentations

#### *1.1. Light sources for photoisomerization*

PDPES E-to-Z photoisomerization was achieved using a UV LED ($\lambda = 365 \pm 15$ nm, 3 W, Lepro PR110019), and reverse *Z*-to-*E* isomerization was driven using a blue LED ($\lambda = 475 \pm 25$ nm, 4.8 W, Tesfish 24-5050RGB-W1).

#### *1.2. Microscopy*

Brightfield microscopy was performed on a Nikon Optiphot-2 microscope equipped with a 1.25 NA condenser and a 4× Plan Achromat objective (0.1 NA; 40× total magnification) under red illumination ($\lambda = 650 \pm 25$ nm, 4.8 W, Tesfish 24-5050RGB-W LED) to avoid spectral overlap with PDPES absorption (Figure S1). Image sequences were recorded using an AmScope MU300 camera and AmScope software calibrated with a 0.01 mm stage micrometer.

#### *1.3. UV-vis spectroscopy*

UV-Vis absorption spectra were recorded at room temperature on an Agilent Cary 100 spectrophotometer using a 1 cm path-length quartz cuvette. Spectra were acquired on f/2 solution over the 300–500 nm range with a 0.5 nm data interval. All spectra were baseline-corrected against f/2 medium and recorded immediately after irradiation in the dark to minimize thermal back-isomerization.

#### *1.4. NMR spectroscopy*

$^{1}H$ and $^{13}C$ NMR spectra were recorded at 298 K on a Bruker Avance Neo 300 MHz spectrometer equipped with a 5 mm BBO probe (PA BBO 300S1 BBF-H&F-D-05 Z) using $D_2O$, $CDCl_3$ or DMSO-$d_6$ as the solvents. Shifts ($\delta$) are given in parts per million with respect to solvent residual peak and coupling constant (J) are given in Hertz. The following abbreviations were used to explain the multiplicities: s = singulet, d = doublet, t = triplet, and m = multiplet.

##### *1.5. High resolution mass spectrometry (HRMS)*

High-resolution mass spectrometry analyses were performed at the YSciCore Mass Spectrometry Facility (York University, Toronto, ON, Canada) using a SCIEX ZenoTOF 7600 mass spectrometer coupled to a Waters ACQUITY UPLC M-Class system. Samples were analyzed in positive electrospray ionization (ESI) mode. Data acquisition and processing were carried out using SCIEX OS software.

#### 2. Supplementary methods

##### *2.1. f/2 media preparation*

The f/2 medium was prepared following the University of Waterloo (Canadian Phycological Culture Centre) method [S1, S2]. The exact composition of the f/2 medium can be viewed below per 1 L of distilled $H_2O$. Replicate seawater was prepared by combining salt solutions I and II. Subsequently, trace metal solution and nutrient solution were added to make the final f/2 medium.

| **Salt solution I** | **Concentration (g/L d$H_2O$)** |
| --- | --- |
| 1. NaCl | 20.758 g/L |
| 2. $Na_2SO_4$ | 3.477 g/L |
| 3. KCl | 0.587 g/L |
| 4. $NaHCO_3$ | 0.170 g/L |
| 5. NaBr | 0.0746 g/L |
| 6. $H_3BO_3$ | 0.0225 g/L |
| 7. NaF | 0.0027 g/L |
| 8. $NaH_2PO_4$ | 0.0005 g/L |
| **Salt solution II** | **Concentration (g/L d$H_2O$)** |

| | |
|---|---|
| 1. $MgCl_2 \bullet 6H_2O$ | 9.395 g/L |
| 2. $CaCl_2 \bullet 2H_2O$ | 1.316 g/L |
| 3. $SrCl_2 \bullet 6H_2O$ | 0.0214 g/L |
| **Metal Solution** | **Molar concentration in final medium** |
| 1. $FeCl_3 \bullet 6H_2O$ | $1 \times 10^{-5}$ M |
| 2. $Na_2EDTA \bullet 2H_2O$ | $1 \times 10^{-5}$ M |
| 3. $CuSO_4 \bullet 5H_2O$ | $4 \times 10^{-8}$ M |
| 4. $Na_2MoO_4 \bullet 2H_2O$ | $3 \times 10^{-8}$ M |
| 5. $ZnSO_4 \bullet 7H_2O$ | $8 \times 10^{-8}$ M |
| 6. $CoCl_2 \bullet 6H_2O$ | $5 \times 10^{-8}$ M |
| 7. $MnCl_2 \bullet 4H_2O$ | $9 \times 10^{-7}$ M |
| **Nutrient Solution** | **Molar concentration in final medium** |
| 1. Vitamin B12 (Cyanocobalamin) | 3.70 nM |
| 2. Biotin | 20.5 nM |
| 3. Thiamine HCl | 2.97 µM |

#### *2.2. Directionality study*

For each of the three replicate cell population trajectories, instantaneous displacement vectors were calculated between consecutive time points (9 for each cell at 1s intervals), and the corresponding movement angles ($\theta_i$) were computed relative to the direction of illumination (n = 9, N = 3). Each angle $\theta_i$ was converted into a unit vector ($\mathrm{u}_i$):[S3]

$$\mathrm{u}_i = (\cos \theta_i, \sin \theta_i) \tag{S1}$$

The mean resultant vector R was then calculated as:

$$\mathrm{R} = \frac{1}{n} \sum_{i=1}^{n} \mathrm{u}_i \tag{S2}$$

Where $n$ is the total number of directional observations. The magnitude of the mean resultant vector, R, ranges from 0 (perfectly isotropic motion) to 1 (perfect alignment in a single direction). The Rayleigh test statistic $Z$ was computed as [S3]:

$$Z = nR^2 \tag{S3}$$

Under the null hypothesis that movement directions are uniformly distributed, $Z$ follows a known distribution, allowing computation of a p-value. A statistically significant result ($p < 0.05$) indicates directional bias in motion [S3].

To determine if the observed displacement was non-random, translational dynamics were quantified using mean squared displacement (MSD) analysis. For each trajectory, the MSD was calculated as a function of time lag $(\tau)$ using two-dimensional positional coordinates $(x(t), y(t))$. Where $\tau$ is defined as a temporal separation between two points along a particle’s trajectory. It represents how far apart in time two positions are when computing displacement. The MSD was defined as [S4]:

$$\text{MSD}(\tau) = \langle [x(t + \tau) - x(t)]^2 + [y(t + \tau) - y(t)]^2 \rangle \tag{S4}$$

Where the angle brackets denote an average over all valid time points $(t)$ and, where applicable, across all trajectories [S5]. MSD values were computed for time lags $(\tau)$ of 1 second to 9 second intervals to analyze MSD for each interval throughout the entire cell trajectory for all three cell population trajectories. To characterize the mode of motion, the MSD data was fitted to a power-law model:

$$\text{MSD}(\tau) = A\tau^{\alpha} \tag{S5}$$

Where $A$ is a constant related to motility and $\alpha$ is the scaling exponent. Fits were performed using equation 5 for average MSD of three separate *P. fusiformis* cells from three different populations. Data was presented as an MSD graph with the fit and measured averaged MSD at each $\tau$ from all three cell population trajectories. Standard deviation error bars (±SD) represent measured average MSD with respect to $\tau$ (the number of samples at each $\tau$ varies based on $\tau$ interval). To determine whether the observed motion was consistent with directional motion, the fitted MSD scaling exponent $\alpha$ for each cell (for a total of three cells) was statistically compared to the theoretical ballistic value of $\alpha = 2$. A $\alpha$ of 2 is characteristic of ballistic or strongly directed motion [S4]. A one-sample t-test was applied to assess whether the mean estimated $\alpha$ significantly differed from 2. Statistical significance was evaluated at a significance threshold $\alpha = 0.05$.

### 3. Calculations and raw data

#### 3.1. *Force exerted on P. fusiformis membranes with 500 µM PDPES E under 365 nm irradiation*

**Initial Values and Physical Constants**

Cell dimensions: 237 µm x 130 µm x 130 µm

Cell semi-axis: a = $\frac{237}{2}$ = 118.5 µm = $1.185x10^{-4}$ m ; b = c = $\frac{130}{2}$ = 65 µm = $6.5x10^{-5}$ m

Distance traveled: d = 0.291 mm = $2.91x10^{-4}$ m

Time: t = 5 s

Average acceleration: $a_{acc}$ = 0.05 $mm.s^{-2}$ = $5.0x10^{-5}$ $m.s^{-2}$

Fluid density (water): ρ = 1000 $kg.m^{-3}$

Dynamic viscosity of water: µ = $1.0x10^{-3}$ $Pa.s^{-1}$

**Step 1: Cell volume**

The volume of an ellipsoid is:

$$V = \frac{4}{3}\pi abc = 2.097 \; x \; 10^{-12} \; m^3$$

**Step 2: Cell mass**

Assuming the cell density equals that of water:

$$m = \rho V = 2.097 \; x \; 10^{-9} kg$$

**Step 3: Average velocity**

$$v = \frac{d}{t} = 5.82 \; x \; 10^{5} \; m.s^{-1}$$

**Step 4: Inertial Force**

$$F_{inertiel} = ma_{acc} = 1.05 \; x \; 10^{-13} N$$

**Step 5: Equivalent Sphere Radius**

An equivalent sphere is defined as having the same volume as the ellipsoid:

$$R_{eq} = \left(\frac{3V}{4\pi}\right)^{1/3} = 7.94 \; x \; 10^{-5} \; m$$

**Step 6: Stockes Drag Force**

For creeping flow ($Re \ll 1$), the drag force is:

$$F_d = 6\pi\mu R_{eq} v = 8.71 \; x \; 10^{-11} N$$

**Step 7: Total Force on the Cell**

$$F_{total} = F_{inertiel} + F_d = 8.72 \; x \; 10^{-11} N$$

**Step 8: Ellipsoid Surface Area (Knud Thomsen Approximation)**

The Knud Thomsen approximation for the surface area of an ellipsoid is:

$$S = 4\pi \left(\frac{a^p b^p + a^p c^p + b^p c^p}{3}\right)^{1/p}$$

Where the empirical exponent is $p = 1.6075$

$$S = 8.383 \; x \; 10^{-8} \; m^2$$

**Step 9: Force per Unit Area (Membrane Pressure)**

$$P = \frac{F_{total}}{S} = 1.04 \; x \; 10^{-3} Pa$$

**Step 10: Reynolds Number Check**

$$Re = \frac{\rho v (2R_{eq})}{\mu} = 9.2 \; x \; 10^{-3} \ll 1$$

Thus, the Stockes flow assumption is valid.

#### *3.2. Rayleigh test of directionality*

$$\theta = \begin{matrix} 355.8,357.8,350.6,342.7,347.8,349.7,348.6,346.8,355.7, \\ 348.7,354.3,349.6,352.7,345.8,339.5,352.6,343.4,340.8, \\ 18.1,20.1,15.2,16.3,23.1,21.5,14.3,18.2,19.0 \end{matrix}$$

$$n = 27$$

| i | θ (°) | cos(θ) | sin(θ) |
|---|---|---|---|
| 1 | 355.8 | 0.9973 | −0.0733 |
| 2 | 357.8 | 0.9993 | −0.0384 |
| 3 | 350.6 | 0.9848 | −0.1736 |

| i | θ (°) | cos(θ) | sin(θ) |
|---|---|---|---|
| 4 | 342.7 | 0.9563 | −0.2924 |
| 5 | 347.8 | 0.9747 | −0.2235 |
| 6 | 349.7 | 0.9817 | −0.1903 |
| 7 | 348.6 | 0.9792 | −0.2029 |
| 8 | 346.8 | 0.9740 | −0.2265 |
| 9 | 355.7 | 0.9972 | −0.0750 |
| 10 | 348.7 | 0.9796 | −0.2009 |
| 11 | 354.3 | 0.9950 | −0.0995 |
| 12 | 349.6 | 0.9813 | −0.1924 |
| 13 | 352.7 | 0.9918 | −0.1280 |
| 14 | 345.8 | 0.9694 | −0.2455 |
| 15 | 339.5 | 0.9427 | −0.3336 |
| 16 | 352.6 | 0.9917 | −0.1289 |
| 17 | 343.4 | 0.9587 | −0.2843 |
| 18 | 340.8 | 0.9454 | −0.3259 |
| 19 | 18.1 | 0.9499 | 0.3126 |
| 20 | 20.1 | 0.9396 | 0.3420 |
| 21 | 15.2 | 0.9649 | 0.2626 |
| 22 | 16.3 | 0.9589 | 0.2838 |
| 23 | 23.1 | 0.9205 | 0.3907 |
| 24 | 21.5 | 0.9304 | 0.3666 |
| 25 | 14.3 | 0.9690 | 0.2470 |
| 26 | 18.2 | 0.9497 | 0.3137 |
| 27 | 19.0 | 0.9455 | 0.3256 |

$$\bar{C} = \frac{1}{27} \sum \cos \theta_i = \frac{26.65}{27} = 0.987$$

$$\bar{S} = \frac{1}{27}\sum \sin\theta_i = \frac{0.65}{27} = 0.024$$

$$\mathbf{R} = (\bar{C}, \bar{S}) = (0.987, 0.024)$$

$$R = \sqrt{\bar{C}^2 + \bar{S}^2}$$

$$R = \sqrt{(0.987)^2 + (0.024)^2}$$

$$\boxed{R = 0.987}$$

$$\bar{\theta} = \arctan 2(\bar{S}, \bar{C})$$

$$\boxed{\bar{\theta} = 1.4^\circ}$$

Rayleigh statistic: [S3]

$$Z = NR^2$$

$$Z = 27 \times (0.987)^2 = 26.3$$

$$Z \gg 2$$

$$p < 10^{-6}$$

#### *3.3. MSD calculations*

| **Cell** | Frame | Time (s) | X(um) | Y(um) |
| --- | --- | --- | --- | --- |
| 3 | 1 | 0 | 0 | 0 |
| 3 | 2 | 1 | -24 | -16 |
| 3 | 3 | 2 | -81 | -33 |
| 3 | 4 | 3 | -133 | -48 |
| 3 | 5 | 4 | -184 | -61 |
| 3 | 6 | 5 | -220 | -90 |
| 3 | 7 | 6 | -270 | -100 |
| 3 | 8 | 7 | -309 | -115 |
| 3 | 9 | 8 | -348 | -133 |
| 3 | 10 | 9 | -381 | -153 |
| 2 | 1 | 0 | 0 | 0 |
| 2 | 2 | 1 | -71 | 8 |
| 2 | 3 | 2 | -141 | 32 |
| 2 | 4 | 3 | -180 | 52 |
| 2 | 5 | 4 | -227 | 55 |
| 2 | 6 | 5 | -272 | 67 |
| 2 | 7 | 6 | -319 | 83 |
| 2 | 8 | 7 | -370 | 103 |
| 2 | 9 | 8 | -430 | 125 |

| | | | | |
|---|---|---|---|---|
| 2 | 10 | 9 | -478 | 153 |
| 1 | 1 | 0 | 0 | 0 |
| 1 | 2 | 1 | -61 | 5 |
| 1 | 3 | 2 | -104 | 8 |
| 1 | 4 | 3 | -155 | 11 |
| 1 | 5 | 4 | -210 | 30 |
| 1 | 6 | 5 | -263 | 53 |
| 1 | 7 | 6 | -299 | 60 |
| 1 | 8 | 7 | -361 | 71 |
| 1 | 9 | 8 | -413 | 75 |
| 1 | 10 | 9 | -461 | 98 |

$$\mathrm{MSD}(\tau) = \langle [x(t+\tau) - x(t)]^2 + [y(t+\tau) - y(t)]^2 \rangle$$

| **tau (s)** | **Cell 1** | **Cell 2** | **Cell 3** |
|---|---|---|---|
| **1** | 2866.78 | 3280.78 | 2209.56 |
| **2** | 10949.88 | 12466.63 | 9068.12 |
| **3** | 24652.71 | 25939.86 | 20509.29 |
| **4** | 43222.67 | 44560.50 | 36519.00 |
| **5** | 67990.00 | 68703.60 | 56700.60 |
| **6** | 97133.00 | 99562.75 | 81936.00 |
| **7** | 133238.33 | 139429.67 | 110590.33 |
| **8** | 172421.50 | 193599.50 | 142505.50 |
| **9** | 222125.00 | 251893.00 | 168570.00 |

| **tau (s)** | **Population MSD ($\mu m^2$)** | **SD ($\mu m^2$)** |
|---|---|---|
| **1** | 2785.704 | 311.881 |
| **2** | 10828.208 | 982.947 |
| **3** | 23700.619 | 1638.357 |
| **4** | 41434.056 | 2487.688 |
| **5** | 64464.733 | 3887.528 |
| **6** | 92877.250 | 5515.407 |

| **tau (s)** | **Population MSD (μm²)** | **SD (μm²)** |
| --- | --- | --- |
| **7** | 127752.778 | 8765.373 |
| **8** | 169508.833 | 14821.290 |
| **9** | 214196.000 | 24377.807 |

$$\mathrm{MSD}(\tau) \propto \tau$$

$$\mathrm{MSD}(\tau) \sim \tau^{1.974}$$

$$\mathrm{MSD}(\tau) = A\tau^{\alpha}$$

$$\alpha = 1.974$$

$$\mathrm{MSD}(\tau) = 2.74 \times 10^{3}\tau^{1.974}$$

$$R^2 = 0.992$$

$$t = \frac{\hat{\alpha} - 1}{SE_{\alpha}}$$

$t = 2.556$, $P > 0.125$, $\alpha = 0.05$

#### 4. Azobenzene synthesis

The synthesis of PDPES and AZO-PEG-NMe3+ were achieved in a two-step and three-step synthesis, respectively.

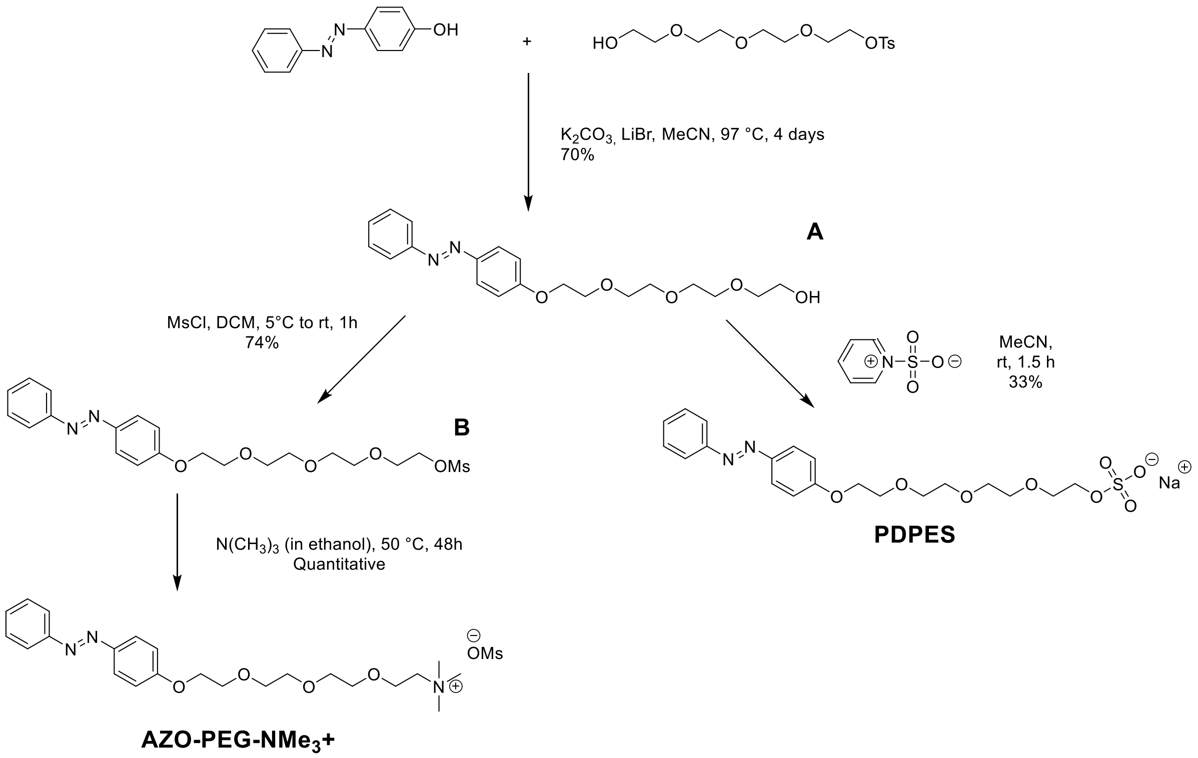

#### Synthesis of intermediate A [S6]

4-Phenylazophenol (200 mg, 1.01 mmol) was dissolved in MeCN (15 mL), followed by the addition of $K_2CO_3$ (349 mg, 2.52 mmol), LiBr (18 mg, 0.20 mmol), and monotosylated tetraethylene glycol (292 µL, 1.01 mmol). The reaction mixture was stirred at 95 °C for 90 h. After cooling to room temperature, the white precipitate was removed by filtration, and the solvent was evaporated under reduced pressure. The crude product was purified by column chromatography on silica gel (DCM/MeOH, 98:2) to afford the desired compound as an orange oil (267 mg, 0.71 mmol, 70% yield). **$^1H$ NMR** (300 MHz, $CDCl_3$) δ 7.97 – 7.83 (m, 4H), 7.57 – 7.39 (m, 3H), 7.03 (d, *J* = 9.0 Hz, 2H), 4.23 (dd, *J* = 5.7, 3.8 Hz, 2H), 3.90 (dd, *J* = 5.6, 3.9 Hz, 2H), 3.79 – 3.66 (m, 10H), 3.61 (dd, *J* = 5.2, 3.6 Hz, 2H). The spectroscopic data are in accordance with those described in the literature.[S6]

#### Synthesis of PDPES [S7]

2-(2-(2-(2-(4-((E)-phenyldiazenyl)phenoxy)ethoxy)ethoxy)ethoxy)ethan-1-ol (0.2464 g, 0.65 mmol) was dissolved in 5 mL of dry Acetonitrile. Sulfur trioxide pyridine complex (Milipore Sigma) (0.15 g, 0.98 mmol) was added to the solution and stirred at room temperature for 1.5 h. To quench the reaction, NaOH (1M) was added until pH 11 was reached. The solvent was removed under reduced pressure. The residue was further purified by extraction with a mix of DCM/Hexanes to give the final product as a red oil. (100mg, 0.21 mmol, 33% yield). **$^1H$ NMR** (500 MHz, $D_2O$) δ (ppm) 7.59 (d (broad), 4H, *J* = 8.6 Hz), 7.3-7.21 (m, 3H), 6.76 (d, 2H, *J*=8.1 Hz), 4.11 (t, 2H, *J*=4.6 Hz), 3.88 (s (broad), 2H), 3.69-3.62 (m, 4H), 3.58-3.50 (m, 8H).**$^{13}C$ NMR** (126 MHz, $D_2O$) δ (ppm) 160.85, 152.00, 146.36, 129.20, 124.60, 122.25, 114.90, 69.72, 69.57, 69.51, 69.47, 68.78, 67.52. **MS** (m/z): (ESI, MeOH) Calculated for $[C_{20}H_{25}N_2O_8SNa_2]^+$: 499.11325, found 499.11270.

#### Synthesis of intermediate B [S8]

Intermediate A (245 mg, 0.62 mmol) was dissolved in dry DCM (7 mL), followed by the addition of $NEt_3$ (182 µL, 1.31 mmol). MsCl (76 µL, 0.98 mmol) was then added dropwise. The reaction mixture was stirred at 0 °C for 45 min and then at room temperature for an additional 15 min. The organic layer was washed twice with 0.1 M HCl, three times with saturated $NaHCO_3$, and three times with brine. The organic layer was dried over $MgSO_4$, filtered, and the solvent was removed under reduced pressure. The crude product was purified by column chromatography on silica gel (DCM/MeOH, 99:1) to afford the desired compound as an orange oil (218 mg, 0.48 mmol, 74% yield).**$^1H$ NMR** (300 MHz, $CDCl_3$) δ 7.96 – 7.83 (m, 4H), 7.58 – 7.39 (m, 3H), 7.03 (d, *J* = 9.0 Hz, 2H), 4.42 – 4.33 (m, 2H), 4.28 – 4.16 (m, 2H), 3.90 – 3.87 (m, 2H), 3.79 – 3.63 (m, 10H), 3.06 (s, 3H). **$^{13}C$ NMR** (75 MHz, $CDCl_3$) δ 161.4, 153.0, 147.3, 130.5, 129.2, 124.9, 122.7, 115.0, 71.0, 70.8, 69.8, 69.4, 69.2, 67.9, 37.9. **HRMS** *m/z* 453.1693, calc. 453.1693 for $C_{21}H_{29}O_7N_2S^+$ $[M+H]^+$.

#### Synthesis of AZO-PEG-$NMe_3$+ [S8]

Intermediate B (206 mg, 0.46 mmol) was dissolved in a 4.2 M solution of trimethylamine ($NMe_3$) in ethanol (2 mL). The reaction mixture was stirred at 50 °C for 48 h. The solvent was removed under reduced pressure, and the resulting oil was washed with warm hexane under sonication. The product was dried under vacuum to afford the desired compound as an orange oil (230 mg, 0.45 mmol, 99% yield). **$^1H$ NMR** (300 MHz, DMSO) δ 7.97 – 7.80 (m, 4H), 7.67 – 7.38 (m, 3H), 7.21 – 7.11 (m, 2H), 4.22 (t, *J* = 4.6 Hz, 2H), 3.86 – 3.76 (m, 4H), 3.63 – 3.48 (m, 10H), 3.09 (s, 9H), 2.31 (s, 3H). **$^{13}C$ NMR** (75 MHz, DMSO) δ 161.3, 152.1, 146.2, 131.0, 129.5, 124.7, 122.3, 115.2, 70.0, 69.8, 69.6, 69.4, 68.9, 67.8, 64.5, 64.1, 53.3, 53.2, 53.1. **HRMS** *m/z* 416.2548, calc. 416.2544 for $C_{23}H_{34}O_4N_3^+$ $[M]^+$.

### 5. NMR spectra

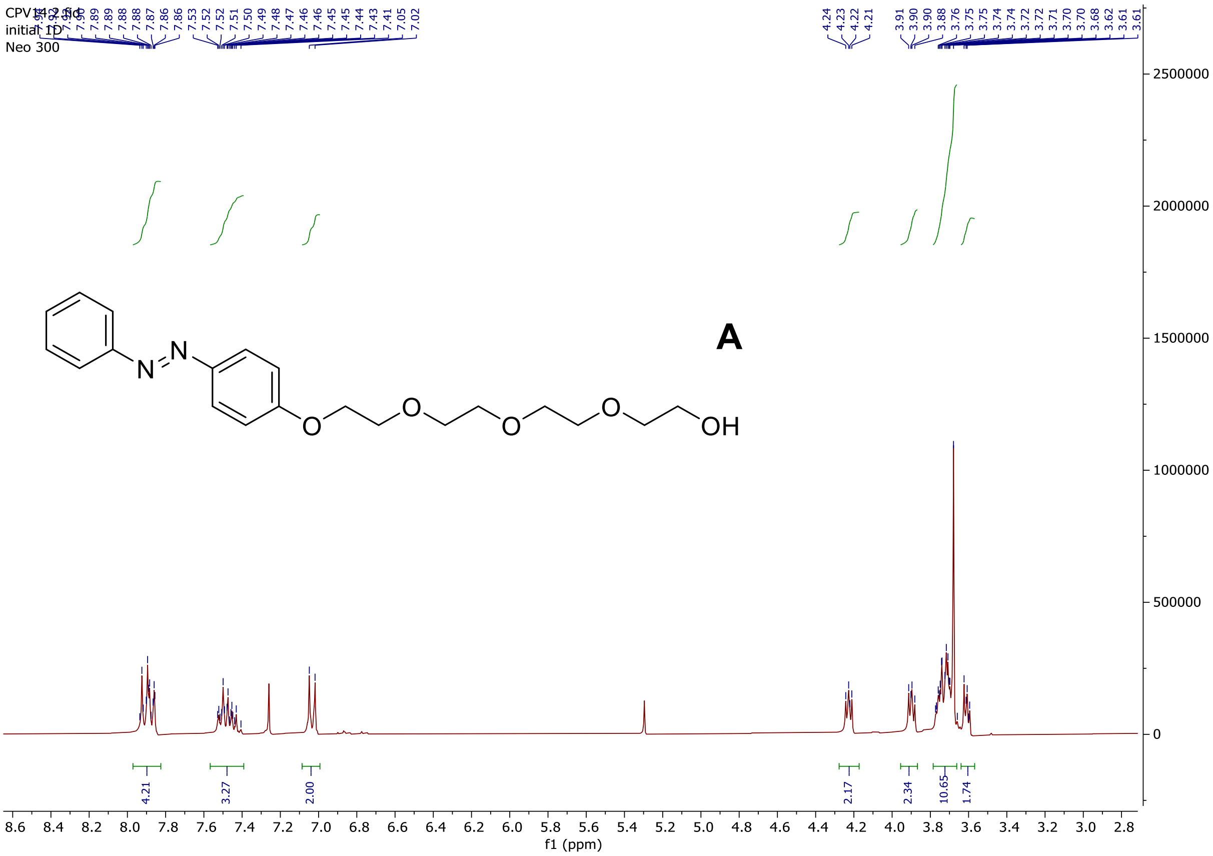

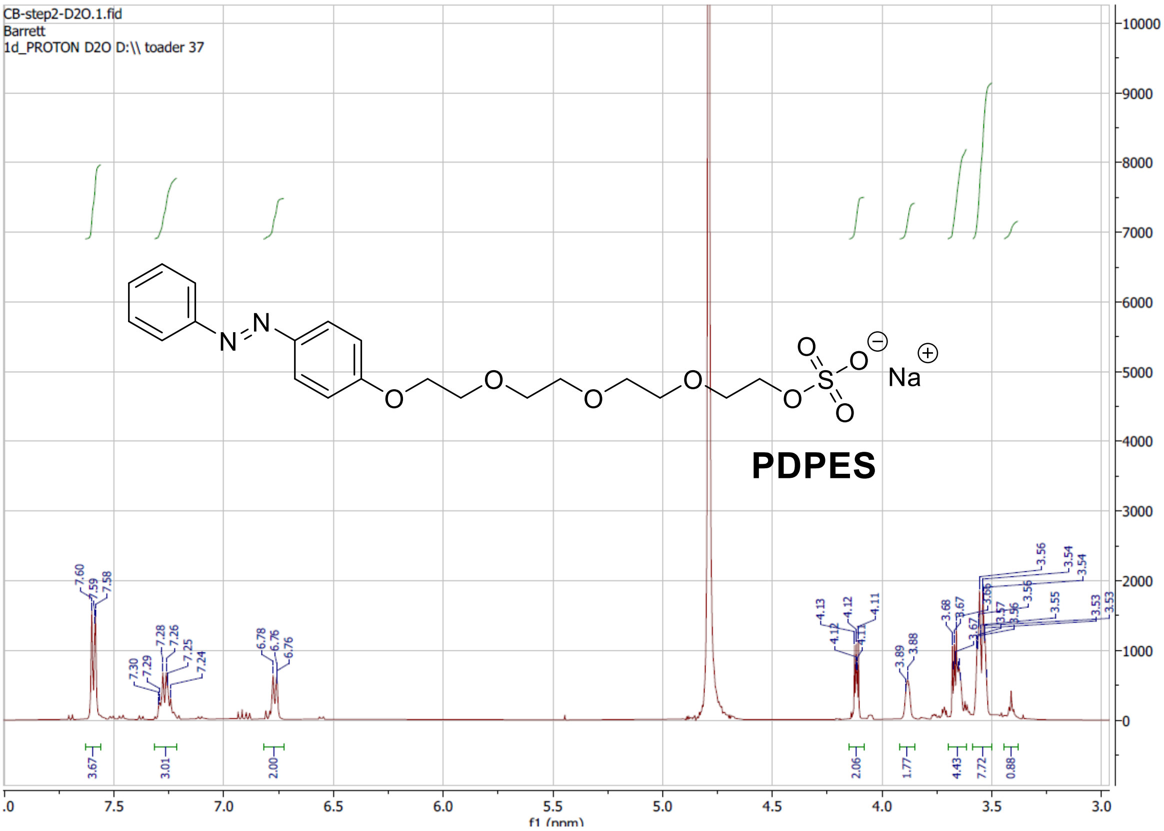

CB-step2-D2O.1.fid
Barrett
1d_PROTON D2O D:\\ toader 37
N N O O O O O S O O O ⊖ Na ⊕
PDPES
7.60 7.59 7.58
7.30 7.29 7.28 7.26 7.25 7.24
6.78 6.76 6.76
4.13 4.12 4.12 4.11 4.11
3.89 3.88
3.68 3.67 3.67 3.66 3.57 3.56 3.56 3.56 3.55 3.54 3.54 3.53 3.53
3.67 3.01 2.00 2.06 1.77 4.43 7.72 0.88
10000 9000 8000 7000 6000 5000 4000 3000 2000 1000 0
.0 7.5 7.0 6.5 6.0 5.5 5.0 4.5 4.0 3.5 3.0
f1 (ppm)


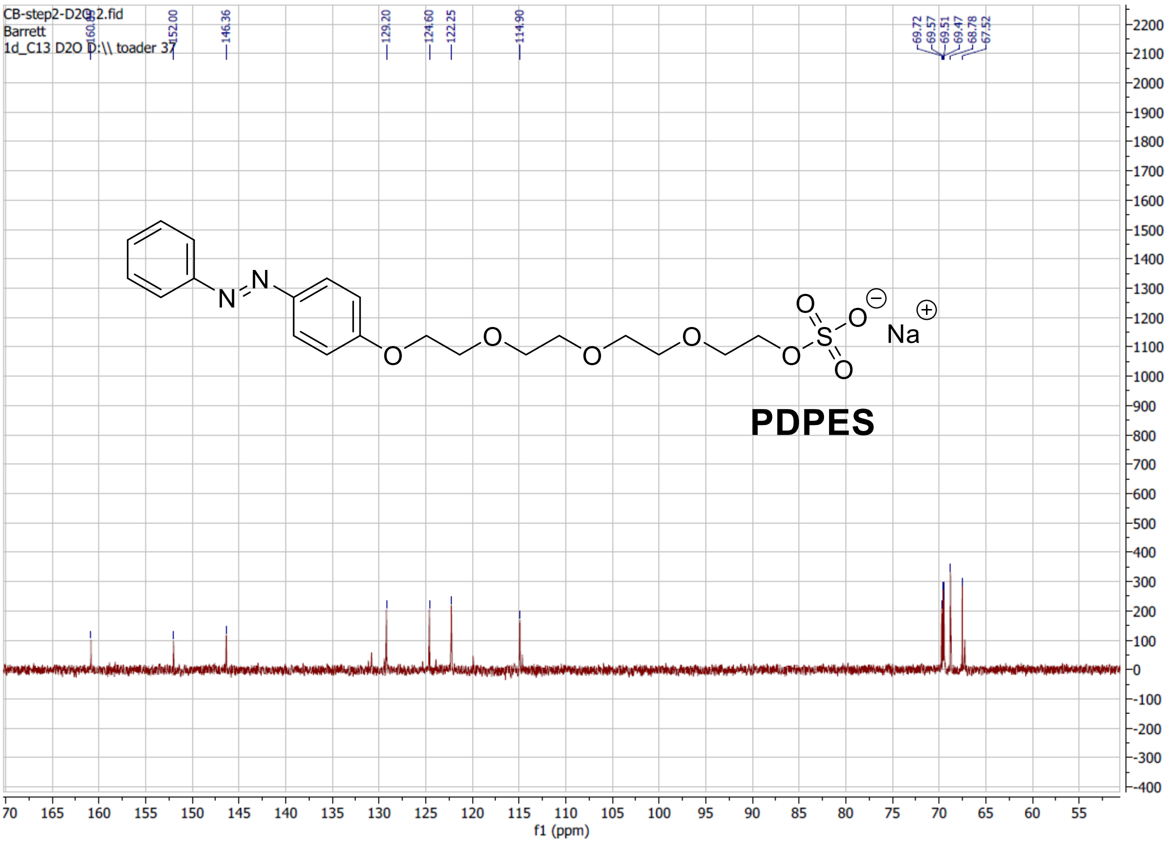

CB-step2-D2O.2.fid
Barrett
1d_C13 D2O D:\\ toader 37
160.85 152.00 146.36 129.20 124.60 122.25 114.90
69.72 69.57 69.51 69.47 68.78 67.52
N N O O O O O S O O O ⊖ Na ⊕
PDPES
2200 2100 2000 1900 1800 1700 1600 1500 1400 1300 1200 1100 1000 900 800 700 600 500 400 300 200 100 0 -100 -200 -300 -400
70 165 160 155 150 145 140 135 130 125 120 115 110 105 100 95 90 85 80 75 70 65 60 55
f1 (ppm)

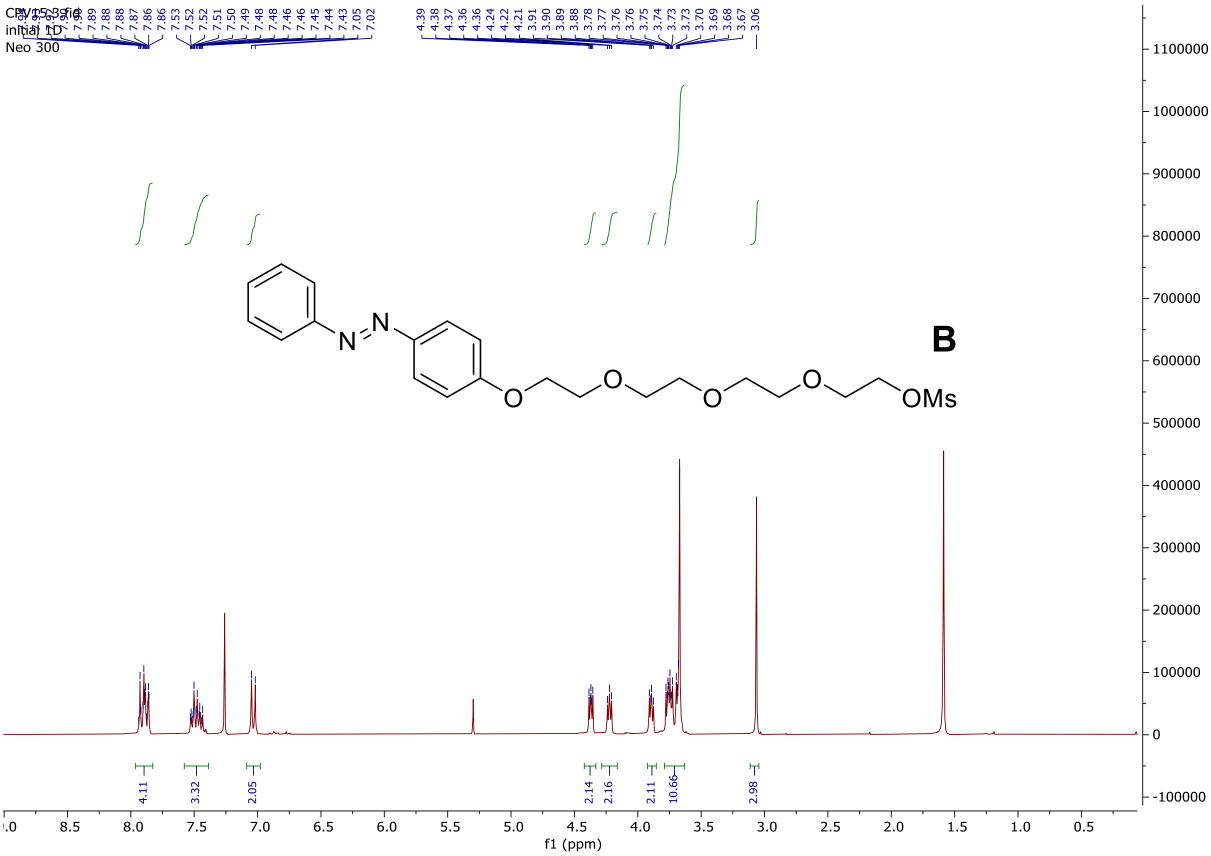

CPV15.3.fid
initial 1D
Neo 300
7.94 7.93 7.92 7.90 7.90 7.89 7.88 7.88 7.87 7.86 7.86 7.53 7.52 7.52 7.51 7.50 7.49 7.48 7.48 7.46 7.46 7.45 7.44 7.43 7.05 7.02
4.39 4.38 4.37 4.36 4.36 4.24 4.22 4.21 3.91 3.90 3.89 3.88 3.78 3.77 3.76 3.76 3.75 3.74 3.73 3.73 3.70 3.69 3.68 3.67 3.06
N N O O O O OMs
B
4.11 3.32 2.05 2.14 2.16 2.11 10.66 2.98
1100000 1000000 900000 800000 700000 600000 500000 400000 300000 200000 100000 0 -100000
.0 8.5 8.0 7.5 7.0 6.5 6.0 5.5 5.0 4.5 4.0 3.5 3.0 2.5 2.0 1.5 1.0 0.5
f1 (ppm)


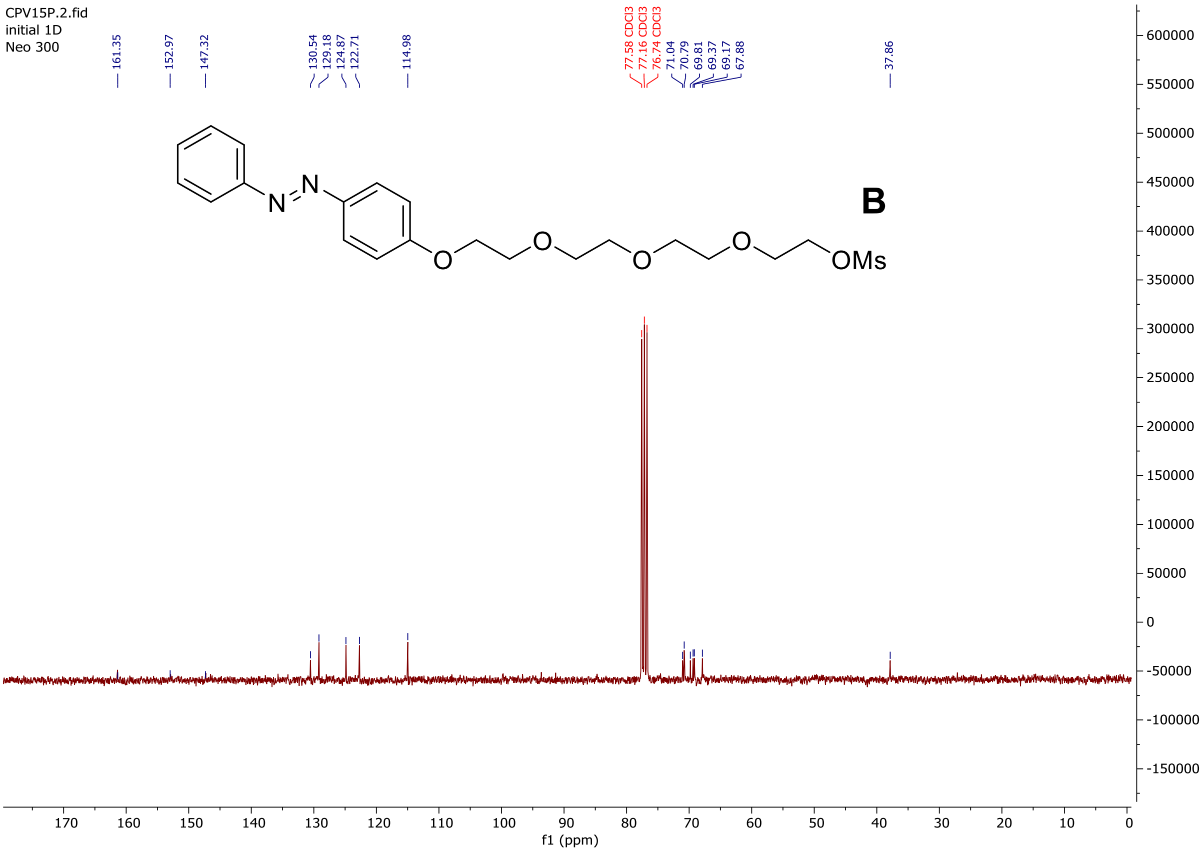

CPV15P.2.fid
initial 1D
Neo 300
161.35 152.97 147.32 130.54 129.18 124.87 122.71 114.98
77.58 CDCl3
77.16 CDCl3
76.74 CDCl3
71.04 70.79 69.81 69.37 69.17 67.88 37.86
N N O O O O OMs
B
600000 550000 500000 450000 400000 350000 300000 250000 200000 150000 100000 50000 0 -50000 -100000 -150000
170 160 150 140 130 120 110 100 90 80 70 60 50 40 30 20 10 0
f1 (ppm)

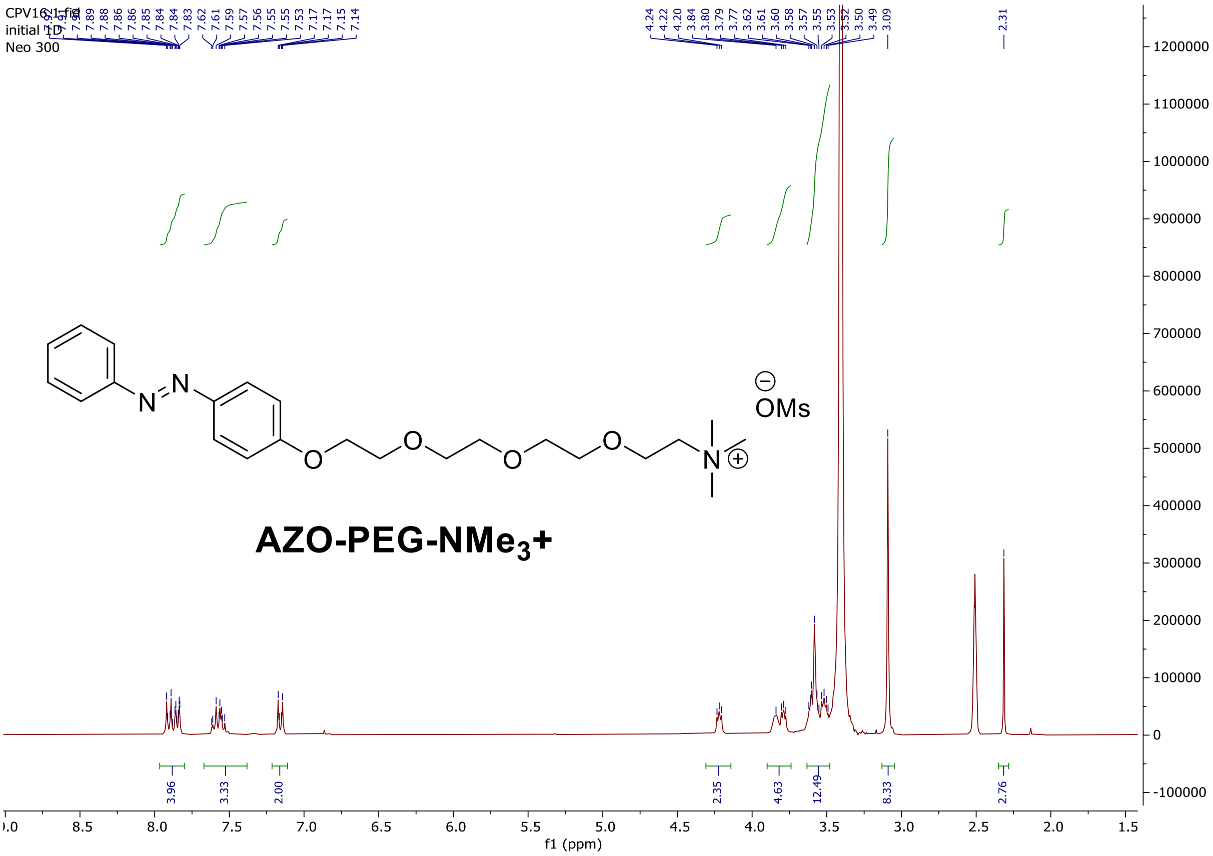

CPV16.1.fid
initial 1D
Neo 300
7.92 7.91 7.90 7.89 7.88 7.86 7.86 7.85 7.84 7.84 7.83 7.62 7.61 7.59 7.57 7.56 7.55 7.55 7.53 7.17 7.17 7.15 7.14
4.24 4.22 4.20 3.84 3.80 3.79 3.77 3.62 3.61 3.60 3.58 3.57 3.55 3.53 3.52 3.50 3.49 3.09 2.31
N N O O O O N ⊕
⊖ OMs
AZO-PEG-$NMe_3$+
3.96 3.33 2.00 2.35 4.63 12.49 8.33 2.76
1200000 1100000 1000000 900000 800000 700000 600000 500000 400000 300000 200000 100000 0 -100000
8.5 8.0 7.5 7.0 6.5 6.0 5.5 5.0 4.5 4.0 3.5 3.0 2.5 2.0 1.5
f1 (ppm)


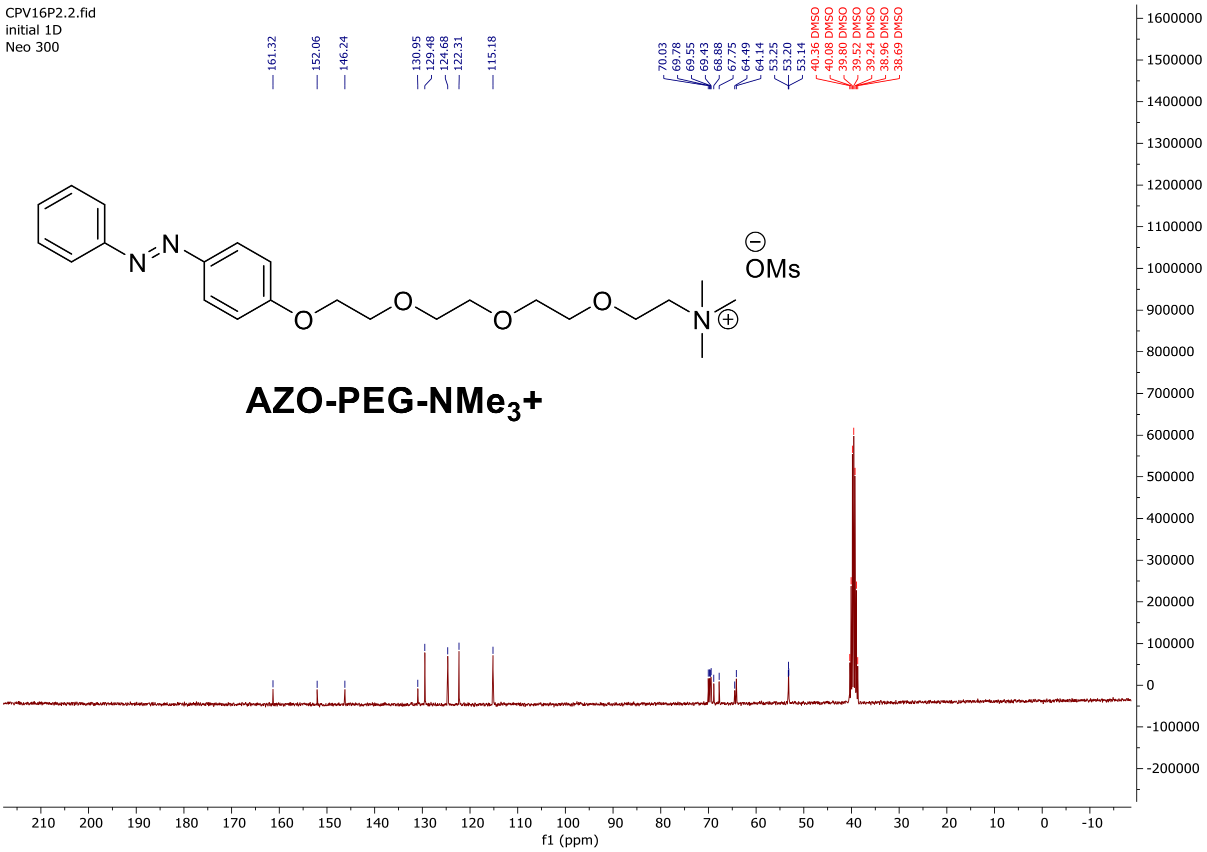

CPV16P2.2.fid
initial 1D
Neo 300
161.32 152.06 146.24 130.95 129.48 124.68 122.31 115.18
70.03 69.78 69.55 69.43 68.88 67.75 64.49 64.14 53.25 53.20 53.14
40.36 DMSO
40.08 DMSO
39.80 DMSO
39.52 DMSO
39.24 DMSO
38.96 DMSO
38.69 DMSO
N N O O O O N ⊕
⊖ OMs
AZO-PEG-$NMe_3$+
1600000 1500000 1400000 1300000 1200000 1100000 1000000 900000 800000 700000 600000 500000 400000 300000 200000 100000 0 -100000 -200000
210 200 190 180 170 160 150 140 130 120 110 100 90 80 70 60 50 40 30 20 10 0 -10
f1 (ppm)

### 6. Supplementary data

#### *6.1. Absorption spectra and cellular uptake of AZO-PEG-$NMe_3^+$*

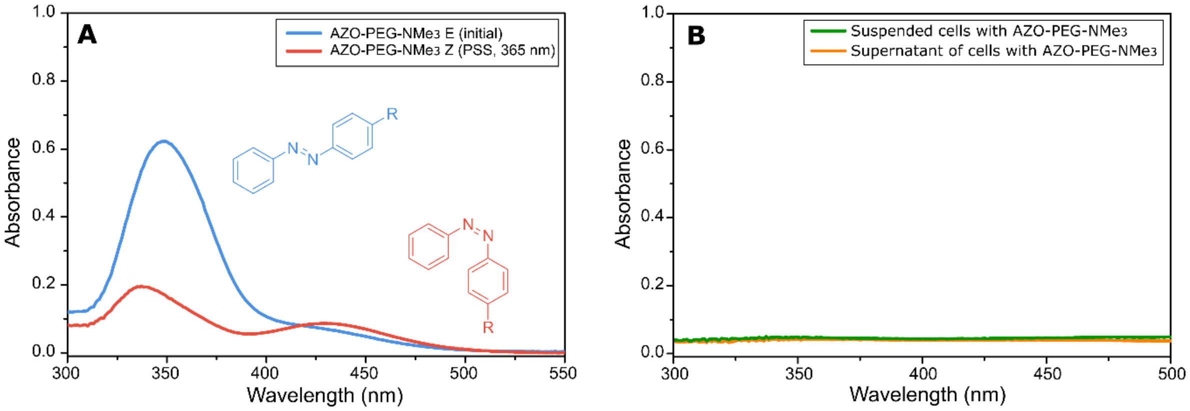


**Supplementary Fig. 1 | Optical characterization and cellular uptake of AZO-PEG-$NMe_3^+$.** (A) UV–Vis absorption spectra of AZO-PEG-$NMe_3^+$ (50 µM) in its *E* and *Z* forms (photostationary state reached after 10 s of irradiation at 365 nm). (B) UV-Vis absorption spectra of washed *P. fusiformis* cells in suspension following incubation with AZO-PEG-$NMe_3^+$ (E), along with the corresponding supernatant. All spectra were baseline-corrected by subtracting the f/2 medium reference.

#### *6.2. Movie of P. fusiformis movement upon PDPES (E, 500 µM) incorporation and 365 nm directional irradiation*

**Supplementary Video 1 | Light-induced displacement of *P. fusiformis* mediated by PDPES.** Real-time optical microscopy recording showing a suspended *P. fusiformis* cell incubated with 500 µM PDPES (E) under directional 365 nm UV LED irradiation (incident from the right at 180°, $d$ = 5 cm). The stage micrometer scale at the bottom of the frame corresponds to 100 µm per major division (10 µm per minor division).

#### *6.3. Absorption control experiments*

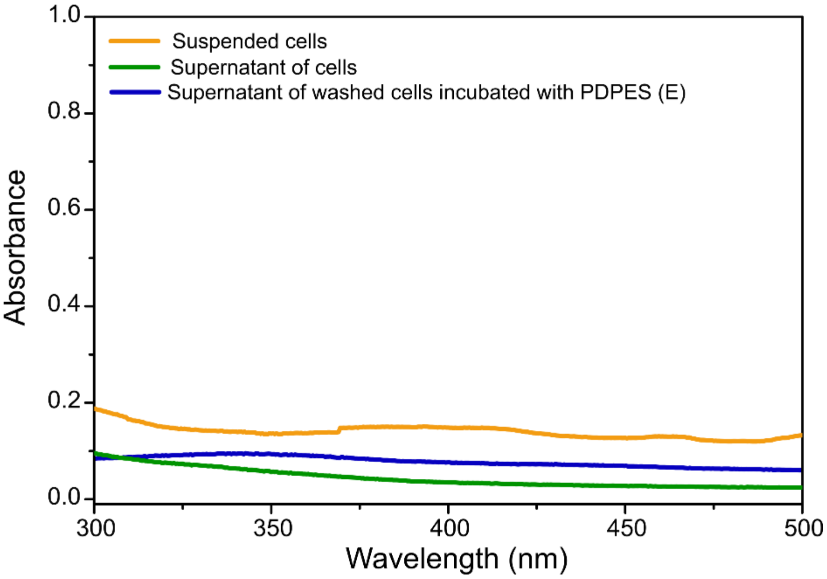


**Supplementary Fig. 2 |** Absorption spectra of suspended cells in f/2 solution without PDPES and corresponding supernatant and absorption spectra of the supernatant of cells incubated with PDPES (E) and subsequently washed to remove PDPES excess.

#### *6.4. Microscopic image of a P. fusiformis cell*

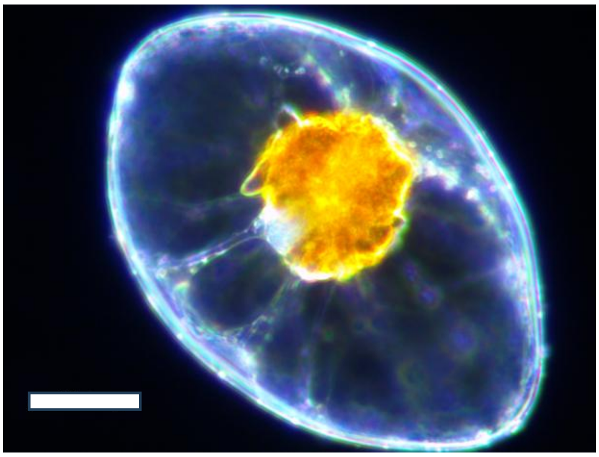

**Supplementary Fig. 3 |** A typical *P. fusiformis* cell observed under dark field microscopy at 200X magnification. Note the fusiform cell shape of the outer membrane and the position of the orange-colored chloroplast that engulfs the nucleus. Scale bar represents 50 μm.

#### *6.5. Microscopy setup for cell motion studies*

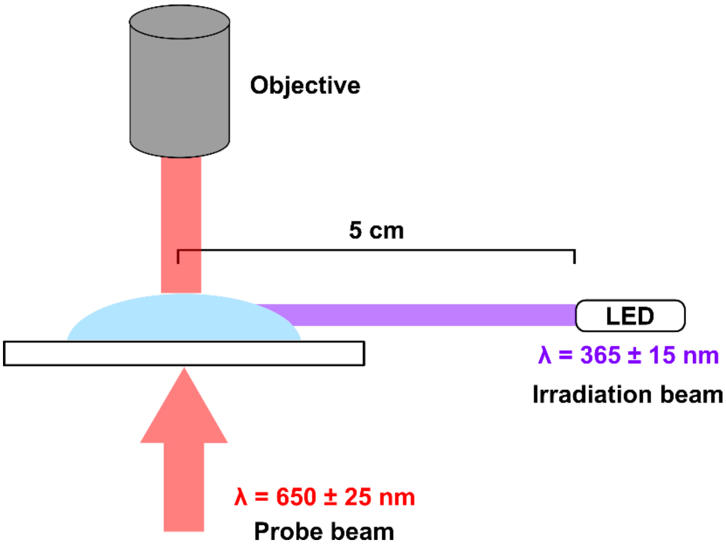


**Supplementary Fig. 4 | Schematic depiction of *P. fusiformis* cell locomotion study setup under the Optiphot 2 microscope.** Blue drop represents suspended *P. fusiformis* cells under observation. The UV light source was replaced with other wavelength sources, as described for other control experiments.

#### *6.6. Control experiments overview*

| Entry | Azobenzene | Irradiation | Controlled parameter |
|---|---|---|---|
| 1 | PDPES 500 µM (E) | $\lambda_{E-Z}$ = 365 nm | Reference |
| 2 | No | No | Intrinsic cell movement |
| 3 | No | $\lambda_{E-Z}$ = 365 nm | Cell movement without PDPES under irradiation |
| 4 | PDPES 500 µM (E) | No | Cell movement without irradiation |
| 5 | PDPES 50 µM (E) | $\lambda_{E-Z}$ = 365 nm | PDPES concentration |
| 6 | PDPES 500 µM (E) | 532 nm | Non-absorption wavelength |
| 7 | PDPES 500 µM (Z) | $\lambda_{Z-E}$ = 475 nm | Z-E back reaction |
| 8 | PDPES 500 µM (Z) | $\lambda_{E-Z}$ = 365 nm | Fully Z isomerization |
| 9 | AZO-PEG-$NMe_3$+ 500µM (E) | $\lambda_{E-Z}$ = 365 nm | Azobenzene structure and charge |

**Supplementary Table 1 |** Controlled experiments performed by variation of PDPES isomer and concentration; irradiation conditions; and azobenzene structure. A Green LED was used as a control reference at a PDPES non-absorbing wavelength ($\lambda = 532 \pm 25$ nm, 4.8 W, Tesfish 24-5050RGB-W).

#### *6.7. Displacement control experiments on lysed P. fusiformis and inorganic silica beads*

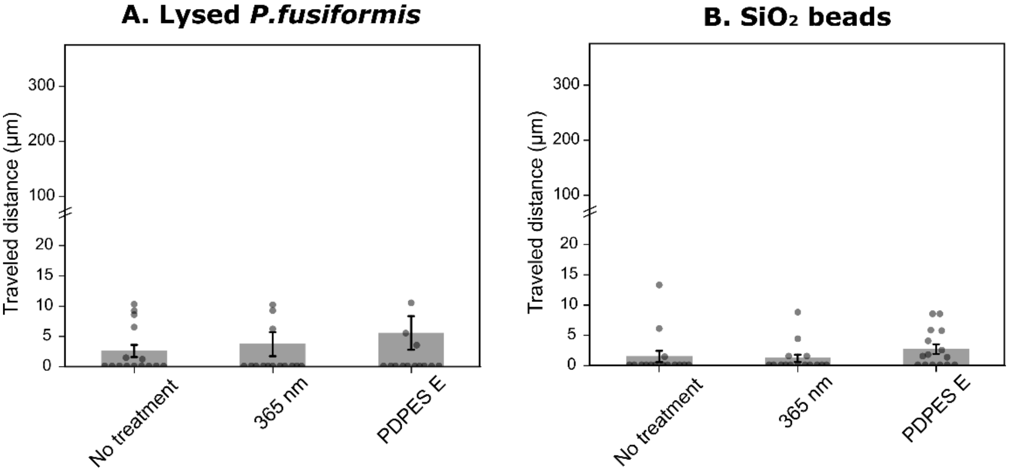


**Supplementary Fig. 5 |** Negative control experiment for lysed cells (A) and silica beads (B) without any treatment, irradiated at 365 nm without PDPES (E) and incorporated with PDPES (E, 500µM) without irradiation.

#### *6.8. Power density measurements as a function of distance from the light source*

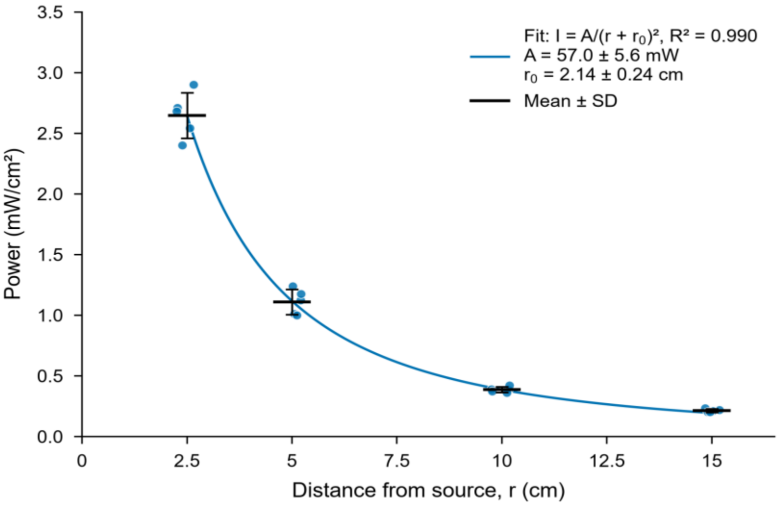


**Supplementary Fig. 6 | Distance dependence of the 365 nm UV LED power density.** Power density I measured as a function of the distance r from the front of the 365 nm UV LED lamp. Blue dots represent individual measurements (n = 6 independent replicates per distance), and black horizontal bars with error bars indicate the mean ± SD. The blue solid line corresponds to a nonlinear least-squares fit to an inverse-square model, $\boldsymbol{I = \frac{A}{(r + r_0)^2}}$ ($\boldsymbol{R^2 = 0.990}$), where $\boldsymbol{r_0}$ accounts for the internal offset between the LED chip and the outer housing.

S2. Canadian Phycological Culture Centre. *f/2 medium using filtered seawater or artificial seawater* (University of Waterloo).

S3. Tranter, C. J. *Advanced Level Pure Mathematics*, 4th edn (Hodder & Stoughton, London, 1986).

S4. H. M. Estabridis, A. Jana, A. Nain, D. J. Odde, “Cell Migration in 1D and 2D Nanofiber Microenvironments,” *Annals of Biomedical Engineering* 46 (2018): 392–403.

S5. J. J. E. Maris, F. T. Rabouw, B. M. Weckhuysen, F. Meirer, “Classification-based motion analysis of single-molecule trajectories using DiffusionLab,” *Scientific Reports* 12 (2022): 9595.

S6. J. Lee, J. M. Park, W.-D. Jang, “Cyclodextrin-bearing telechelic poly(2-isopropyl-2-oxazoline): Extremely large shifts of phase transition temperature by photo-responsive guest inclusion” *Carbohydr. Polym.* **2019**, *221*, 48–54.

S7. F. Höglsperger, B. E. Vos, A. D. Hofemeier, M. D. Seyfried, B. Stövesand, A. Alavizargar, L. Topp, A. Heuer, T. Betz, B. J. Ravoo, “Rapid and reversible optical switching of cell membrane area by an amphiphilic azobenzene” *Nat. Commun.* **2023**, *14*, 3760.

S8. D. Patra, H. Zhang, S. Sengupta, A. Sen, “Dual Stimuli-Responsive, Rechargeable Micropumps via ‘Host–Guest’ Interactions” *ACS Nano* **2013**, *7*, 7674–7679.
